# A Decade in Anti-Cancer Drug Sensitivity Prediction: An in-depth Analysis of Published Deep Learning Models

**DOI:** 10.64898/2026.12.14.773927

**Authors:** Lutz Herrmann, Lisa-Marie Rolli, Lea Eckhart, Zyad Barghouth, Tim Beissbarth, Andrea Volkamer, Kerstin Lenhof

**Author notes:** These authors contributed equally to this work (Lisa-Marie Rolli, Lea Eckhart).

## Abstract

Identifying optimal anti-cancer drugs for tumor treatment continues to be a major challenge. To address this challenge, a vast number of machine learning (ML) approaches has been developed. These models predict drug sensitivity to anti-cancer compounds, typically based on multi-omics cancer cell line data, often combined with molecular drug representations. This task is commonly referred to as anti-cancer drug sensitivity prediction (DSP), and deep learning (DL) approaches have become the most popular ML option. However, differences in employed datasets, preprocessing pipelines, and evaluation strategies often preclude direct comparisons between studies. Here, we re-implemented seven DL approaches from the past decade and trained and evaluated them on a unified dataset in several distinct experimental settings: cell-blind (cell lines in test set unseen during training), drug-blind (drugs unseen), and random (both seen), for both regression and classification. We show that none of the tested DL models consistently and significantly outperforms simpler baselines across the tested settings. Especially in the cell-blind and drug-blind settings, overall performance was poor, with at best only marginal improvements compared to a simple mean predictor baseline. Furthermore, our analyses suggest that model predictions are strongly influenced by two dataset properties, i.e., cell line sensitivity tendencies and drug concentration ranges, instead of drug- and cell line-specific sensitivity patterns. To advance the field, we recommend reporting multiple complementary error and ranking metrics evaluated at both the cell line and drug level, alongside further investigation into alternative drug sensitivity metrics.

## Introduction

Deep learning (DL) architectures have achieved state-of-the-art performance in a wide range of tasks in computer vision, speech recognition, and natural language processing (1). They have also shown potential for life science applications with breakthroughs such as AlphaFold (32) and have become extremely popular to model complex biomedical systems (36; 4; 79; 17). As such, DL has also been employed in anti-cancer drug sensitivity prediction (DSP), where machine learning (ML) is commonly used to predict the sensitivity of a cancer cell line (CL) towards a specific anti-cancer drug. To this end, CL omics-based input features such as gene expression, mutation status, or copy number alterations are often combined with molecular representations of the drug to predict a sensitivity measurement derived from dose response experiments such as the IC_50_ or area under the curve (AUC) (9; 82; 48; 13; 44; 19; 75; 48; 55; 54; 67; 12; 52; 71; 10; 38; 6; 47;60; 20; 58; 35; 31; 14; 61; 22; 33; 84; 46; 39; 64; 56). Usually, these methods aim to assist in personalized cancer therapy or drug discovery to develop new anti-cancer compounds. To our knowledge, one of the earliest neural network-based methods for DSP was developed by Menden et al. in 2013 (54). Since then, a plethora of ML and especially DL methods have been published for DSP (9; 82; 48; 13; 44; 19; 75; 48; 55; 54; 67; 12; 52; 71; 10; 38; 6; 47; 60; 20; 26; 58; 35; 31; 14; 61; 22; 33; 84; 46; 39; 64). Data for model training usually stems from the Cancer Therapeutics Response Portal (CTRP) (66), the Cancer Cell Line Encyclopedia (CCLE) (5), and the Genomics of Drug Sensitivity in Cancer (GDSC) databases (80).

To categorize published DL models, we propose and use the following multi-dimensional classification scheme with three defining dimensions: (1) drug handling (single- vs. multi-drug), (2) output structure (single- vs. multi-task) and (3) task type (regression, classification, or both). Note that single-drug models are trained for one specific drug. Therefore, they typically do not use any drug input features and cannot be used to cast predictions for new drugs. In contrast, multi-drug models often encode the different drugs in the dataset and can, thus, usually make predictions for new drugs. Lastly, single-task models are methods that have only a singular output node, whereas multi-task models have more than one. Thus, the output nodes of a multi-task model can correspond to multiple drugs, multiple task types (i.e., regression and classification), or both. In Figure 1, we show examples of methods along the first two dimensions with the third dimension mostly omitted, as task type typically does not strongly affect model architecture in DSP, except when multi-task models perform simultaneous regression and classification (lower left in Figure 1). As detailed in Table S2, published DL approaches are predominantly multi-drug, single-task architectures; no single-drug, multi-task DL approaches were found.

**Fig. 1.**
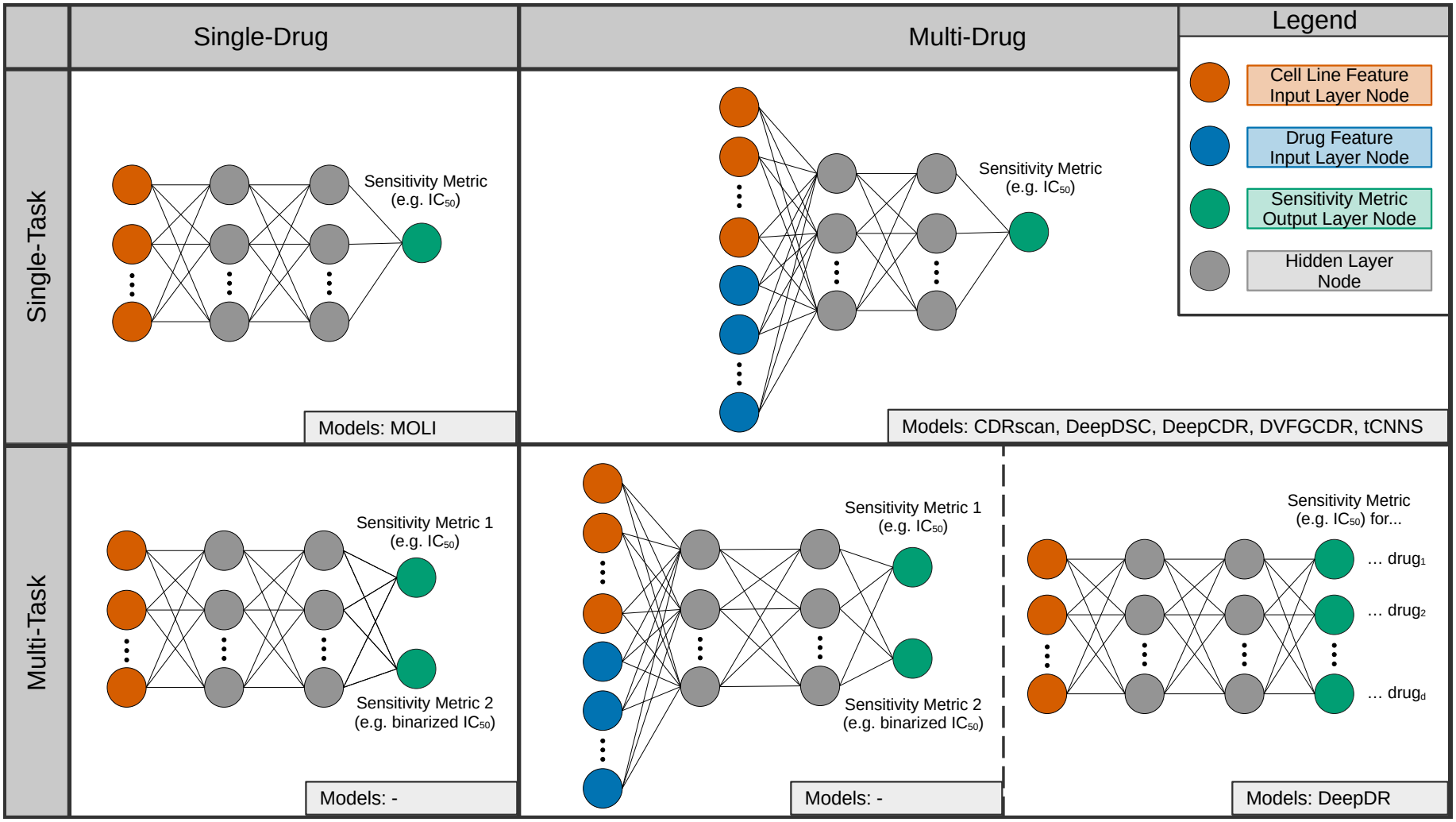
Overview of different deep learning model architectures along the two primary axes of our multi-dimensional classification scheme. The figure depicts simple high-level examples of neural networks that represent specific architectures along the drug handling (single- vs. multi-drug) and output structure (single- vs. multi-task) axes. The deep learning architectures evaluated in this benchmarking are listed according to their category.

Notably, the architecture also constrains the applicable evaluation strategy. Three primary evaluation strategies are usually distinguished in the DSP literature (56). They vary in how data needs to be split for training, validation, and testing:

- For drug repurposing (i.e., the application of approved drugs to a new cancer type) or data imputation, random splitting of the whole dataset usually is sufficient.
- For personalized medicine applications (i.e., the application of an approved drug to a new patient/CL), models should be evaluated on unseen CLs (cell-blind), by ensuring that cell lines in the training, validation and test sets are distinct.
- For drug discovery (i.e., the application of a novel drug to established CL models), models should be evaluated on unseen drugs (drug-blind), by ensuring that drugs in the training, validation and test sets are distinct.

As already indicated, not all models can be evaluated in all of these settings due to their architecture. For example, single-drug models cannot be evaluated in a drug-blind setting as they cannot make predictions for unseen compounds (further examples will be given in Methods). Beyond architecture and proposed evaluation strategy, fair comparisons across the literature are hindered by differing data selection and preprocessing steps or varying performance metrics. Consequently, answering which model or architecture is best for a given application remains difficult.

Several benchmarkings have been published that address this question, each with a specific focus (cf. Table 1): Chen and Zhang (11) benchmarked published approaches in 2021 but only performed regression experiments with GDSC data without performing hyperparameter optimization of the tested models. Eckhart et al.’s work was centered on evaluating different dimensionality reduction and ML methods but did not focus on benchmarking published models (21). Recently, Bernett et al. (7) did a thorough analysis of ML methods on many DSP datasets, yet only one published model was included. Tran et al. benchmarked one specific model called TGSA by Zhu et al. (83), which was compared to numerous neural network baselines (72). The focus of Partin et al.’s framework is on across-dataset generalization in DSP but did not include cell-blind or drug-blind experiments (57).

**Table 1.** Comparison of multiple evaluation properties of different benchmarks of machine learning approaches for drug sensitivity prediction.

| Property | Chen and Zhang 2022 (11) | Eckhart et al. 2024 (21) | Bernett et al. 2026 (7) | Tran et al 2026 (72) | Partin et al. 2026 (57) | Ours |
|---|---|---|---|---|---|---|
| Regression | ✓ | ✓ | ✓ | ✓ | ✓ | ✓ |
| Classification | ✗ | ✗ | ✗ | ✗ | ✗ | ✓ |
| Leakage-Free | ✓ | ✓ | ✓ | ✓ | ✗ | ✓ |
| ML Baselines | ✓ | ✓ | ✓ | ✓ | ✓ | ✓ |
| Naive Baseline | ✗ | ✓ | ✓ | ✓ | ✗ | ✓ |
| Multiple published methods | ✓ | ✗ | ✗ | ✗ | ✓ | ✓ |
| Multiple Datasets | ✗ | ✗ | ✓ | ✓ | ✓ | ✗ |
| Hyperparam. Optimization | ✗ | ✓ | ✓ | ✓ | ✗ | ✓ |
| Statistical Testing | ✗ | ✗ | ✓ | ✗ | ✓ | ✓ |

Despite these efforts, no study to date has systematically compared published DSP DL methods while explicitly accounting for underlying architectural differences. To bridge this gap, we created a unified and standardized benchmark. Unlike existing studies, we evaluate both, regression and classification models. Furthermore, we perform hyperparameter optimization, model training and testing on a unified dataset utilizing 2x5 repeated cross-validation for statistical stability and significance testing. Importantly, we evaluate all three splitting strategies, namely cell-blind, drug-blind, and random, to assess model performance across different settings. Since performance measures on a test set with different drug-cell line pairs might be misleading (15), we investigate the model predictions for each drug and cell line. Finally, we do not rely on a single metric, but report a range of performance metrics to capture complementary aspects of model performance. We selected and re-implemented the following seven DL models: CDRscan (9), DeepCDR (48), DeepDR (14), DeepDSC (44), DVFGCDR (28), MOLI (67), and tCNNS (47). Our selection aims to cover the variety of architectures in our classification scheme, while accounting for publication dates within the last decade and citation counts (cf. Table 2).

**Table 2.** Overview of the possible data splits for each of the selected models, their assignment of our classification scheme, and whether they were trained for binary classification (blue), regression (yellow), or both (green).

| Model Name | CDRscan | DeepCDR | DeepDR | DeepDSC | DVFGCDR | MOLI | tCNNS |
|---|---|---|---|---|---|---|---|
| Year | 2018 | 2020 | 2019 | 2019 | 2025 | 2019 | 2019 |
| Citation Count | 330 | 297 | 254 | 133 | 2 | 438 | 192 |
| Single-/Multi-Drug | multi | multi | multi | multi | multi | single | multi |
| Single-/Multi-Task | single | single | multi | single | single | single | single |
| Random Split | ✓ | ✓ | ✗ | ✓ | ✓ | ✗ | ✓ |
| Cell-blind Split | ✓ | ✓ | ✓ | ✓ | ✓ | ✓ | ✓ |
| Drug-blind Split | ✓ | ✓ | ✗ | ✓ | ✓ | ✗ | ✓ |

We show that none of the seven tested state-of-the-art architectures is inherently superior, which holds across all our evaluation strategies (random, cell-blind, drug-blind). In fact, we found that a simple random forest or feedforward neural network baseline performed at least on par. While all models outperform a naive mean predictor baseline in the random split setting, this is not the case in the cell-blind setting. In this setting, all models predict drug responses close to the drug-specific mean/majority-class (regression/classification) response from the training data, and exhibit limited capability to rank cell lines per drug. In the drug-blind setting, we observe substantially elevated errors, suggesting a failure to generalize to unseen drugs. However, despite high errors, the models retained notable ranking capability across cell lines. We tested whether altering the drug representation (Morgan fingerprints, MACCS keys, one-hot encoded identity, MoLFormer, RDKit descriptors, graph neural network embeddings) improves model performance, which we, however, could not confirm. Our in-depth analysis of the observed prediction patterns, i.e., low error but comparatively poor ranking in the cell-blind setting, and conversely high error but preserved ranking in the drug-blind setting, suggests that model predictions are strongly influenced by two dominant patterns within the dataset: In the cell-blind setting, models rely on drug-specific concentration ranges to minimize error for unseen cell lines, effectively predicting drug-specific means. Conversely, in the drug-blind setting, models leverage a general cell line sensitivity tendency shared across the majority of drugs (supposedly driven by proliferation or tissue type) to maintain ranking consistency, while incurring high error due to unseen drug concentration ranges. We recommend investigating whether these patterns of specific drug ranges and general sensitivities of CLs persist in other datasets, and whether other sensitivity metrics such as the CMax-viability (40) resolve them.

## Methods

### Data

We employed the GDSC2 (release 8.5) (80) database for our experiments. The raw dose response matrices were downloaded from the GDSC website and processed with the gdscIC50 R package (73) (version 0.99.4) to normalize the data, perform curve fitting and remove curves with root mean squared error above 0.3. For regression experiments, we followed the common practice to use natural log IC_50_ values derived from the fitted curves. For classification experiments, we determined an IC_50_ threshold for each drug by using the implementation of Lenhof et al. (41) of the approach introduced by Knijnenburg et al. (34). Based on these thresholds, a sample is considered ‘sensitive’ (1) if the IC_50_ is smaller than this threshold and ‘resistant’ (0) else. We used copy number alteration, methylation, mutation, and gene expression data, as well as cancer features (combination of pan-cancer specific mutations and copy number alterations) from the GDSC. Drug features were derived from the available SMILES strings (77; 76) and depend on the specific neural network architecture but typically are molecular fingerprints, physicochemical properties, and graph-based representations. We filtered drugs for duplicate entries and missing SMILES strings. To guarantee a fair comparison between models, we ensured that an identical set of cell lines and drugs can be used for all models. To this end, we removed CLs with missing omics features and, to meet DeepDR’s requirement for a complete feature-response matrix, employed a boolean satisfiability (SAT) solver to identify the largest subset of cell lines and drugs with complete data (cf. Supplememts Section ‘Finding Maximum Set of Cell Lines *×* Drugs’). Further details on dataset preparation can be found in the supplementary material. The final GDSC dataset consists of 569 CLs and 198 drugs, resulting in 112,662 entries in total.

### Experimental Settings

Given our dataset, we trained regression and classification models for three data splitting strategies commonly used in the literature (44; 72; 48; 47; 11; 7):

- Random Split (a.k.a. leave-pairs-out): By randomly splitting CL-drug combinations into training, testing and validation sets, each model is evaluated on unseen CL-drug combinations, while the likelihood of having seen all drugs and all CLs during training is extremely high (*P* ≈ 1 − 2.22 *·* 10^−136^ ≈ 1; for our dataset of 198 drugs and 569 CLs). This strategy models a drug repurposing or data imputation experiment best, where both, the set of CLs and drugs, are known, yet predictions can be made for new combinations.
- Cell-blind Split (a.k.a. leave-cells-out, cancer-blind): By grouping the data by CL and splitting these groups into training, testing and validation sets, we can ensure that the test set only contains CLs that were unseen during training and validation. While CLs are only a proxy for patients, the cell-blind split should be considered a more application-oriented evaluation strategy for models proposed in a personalized medicine setting.
- Drug-blind Split (a.k.a. leave-drugs-out): Similar to the cell-blind case, we group the dataset by drugs rather than by CLs. Thereby, we ensure that there is no overlap of drugs between the training, testing, and validation sets. This model evaluation provides a more realistic setting for applications in drug discovery and drug design.

### Deep Learning Models

We categorized published DL approaches by the classification scheme established in the introduction and selected the following seven models, aiming for good overall coverage of architecture types, a publication date within the last decade, and high citation count: CDRscan (9), DeepCDR (48), DeepDR (14), DeepDSC (44), DVFGCDR (28), MOLI (67), and tCNNS (47). An overview of the selected models and their properties can be seen in Table 2. We also highlight, in which setting these models were originally evaluated. By design, not every model could be evaluated in every setting due to specific model characteristics:

- Single-drug models like MOLI cannot be evaluated in the drug-blind or random split as they train a separate model for each drug. While their failure to generalize to novel compounds is inherent to their lack of drug representation, the random split scenario is nuanced. Because there is only one response value per CL-drug pair, a global random split effectively becomes a cell-blind one for each drug-specific model, testing generalization to unseen CLs rather than unseen CL-drug pairs.
- Multi-task models like DeepDR cannot be evaluated in the random or drug-blind split, as predictions are made for all drugs in the dataset simultaneously. As a result, the data matrix collapses into a fixed response vector per CL, precluding splitting by anything other than CLs.

To avoid additional evaluation bias, we decided to abstain from changing the authors’ chosen task (regression, classification, both) and did not convert regression models to classification models or vice versa. For further information on model selection, model implementation, and why a certain model was not employed in a specific experiment, we refer the reader to the Supplement Section ‘Model Implementation and Hyperparameters’.

### Baseline Models

In the following section we describe the three baselines employed in our experiments: a naive DummyPredictor, a simple feedforward neural network we termed “SimpleNet”, and a random forest named MORGOTH by Rolli et al. (64). Information on hyperparameter optimization can be found in the Supplement Section ‘Hyperparameter Tuning’.

#### DummyPredictor

Generally, the DummyPredictor makes predictions on the test set without using any CL omics or molecular features as input; it merely exploits the inherent structure of the labels as we outline below. For regression experiments, the DummyPredictor predicts means of the continuous IC_50_ values: In the random and cell-blind split, the model returns the average IC_50_ for each drug in the training set, such that for a test sample containing drug *d* the model predicts the mean IC_50_ of all training samples that contain *d*. In the drug-blind split, this is not possible, as we enforce the set intersection of testing and training drugs to be empty. Therefore, the Baseline in the drug-blind setting just predicts the mean IC_50_ of all samples in the training set.

For classification, we generally employ binarized IC_50_ values from which we sample 0 and 1 based on their observed probability in the training data. In the random and cell-blind split, the model randomly samples 0 and 1 for each *d* from the probability of occurrence in the training set. Such that, if a drug has 20% sensitive and 80% resistant samples, the model randomly predicts 1 with 20% and 0 with 80% probability for every entry in the test set that contains this drug. For drug-blind experiments, the model simply randomly predicts 0 and 1 with the probability of them occurring in the full (all drugs) training set.

#### SimpleNet

SimpleNet is a single-task, multi-drug, feedforward neural network architecture that can do both regression and classification. It consists of an input layer, two hidden layers of sizes 2000 and 1000, and an output layer of size 1. The input layer receives the concatenation of Morgan fingerprints (256-bit, radius=2) as drug features and the full [0,1]-normalized gene expression values as CL features. The combined input feature vector is passed through the two hidden layers with ReLu activation, followed by the output layer (and a sigmoid layer in the classification experiments). It represents a very straight-forward DL implementation of a DSP model without utilizing more advanced DL architectures, multiple omics input features, or complex drug representations.

#### MORGOTH

Multivariate classificatiOn and Regression increasinG trustwOrTHiness (MORGOTH) by Rolli et al. (64) is used as a random forest baseline. We use the single-drug model that performs both classification and regression simultaneously, making it a multi-task architecture. In line with the original publication, we used gene expression values of the top 50 genes chosen by minimum redundancy maximum relevance feature selection for each drug.

### Model Tuning, Training, and Evaluation

All models were tuned, trained and evaluated using identical splits for CL-drug-pairs and their specific (binarized) IC_50_ value. Each model was allowed to use the specific omics types, drug features and do further feature selection as described in the original publication. Based on the recommendations of Ash et al. (3) and Demšar (18) for statistical model comparisons, we selected 2x5 repeated cross validation (CV) and used Optuna (2) for hyperparameter optimization and ran 20 trials (i.e., 20 hyperparameter combinations) for each split of the CV. We chose 2x5 CV as a trade-off between statistical power and computational feasibility given the high cost of 20 trails per repeat (2), per split (5), per model (on average 5), per experimental setting (3). We treated each split as a separate model and did hyperparameter optimization and model training for each split. Many of the investigated models did not specify any tested hyperparameter combinations. For those, we chose to tune the learning rate and batch size only. The specific ranges can be found in the Supplement Section ‘Hyperparameter Tuning’ as well as the specific hyperparameter ranges we found for the models that reported them. To asses model performance, we utilized common evaluation metrics: In regression, we report the mean squared error (MSE) and root MSE (RMSE) loss, as well as the coefficient of determination (R^2^). Additionally, we employed a class balanced MSE (CBMSE) that equally weights the MSE loss of the binary sample classes (i.e., sensitive and resistant) in the regression task. Furthermore, we calculated two common correlation measurements, the Spearman Correlation Coefficient (SCC) and the Pearson Correlation Coefficient (PCC). Classification experiments were evaluated through frequently used metrics such as accuracy, precision, recall, and specificity. Furthermore, the Mathews Correlation Coefficient (MCC) was employed. The mathematical definitions can be found in the Supplement Section ‘Evaluation Metrics’. The performance metrics were computed on the test set for each of the ten splits from the 2x5 repeated CV. In addition, we computed these metrics “Per Cell” and “Per Drug”, meaning for each split we computed each performance metric for every cell/drug in the test set separately and report the mean for each split (applying fisher transformation where necessary). Statistical analysis of model differences was done with the Friedman-test followed by multiple-testing correction with Nemenyi for every metric and experiment (3; 18).

## Results

To determine which of the selected DL approaches for DSP works best across the potential application scenarios, we trained DSP models for both, regression and classification, using random, cell-blind, and drug-blind data splitting and evaluated various performance metrics (cf. Methods for details of the evaluation). First, we present the results for the regression experiments. Then, we shortly summarize the findings in the classification experiments as they have similar trends to the regression experiments. Next, the drug representation ablation study results are shown, where we analysed for the most prevalent architecture-type (single-task, multi-drug models) whether the choice of drug representation could positively influence performance. Lastly, we perform an in-depth analysis of the observed prediction patterns to interpret our findings. Detailed violin plots for each performance measure with annotations of the results of the statistical significance tests (Friedman-test with post-hoc Nemenyi-test) between the models for all experiments can be found in the Supplement Section ‘Results’.

### Regression Experiments

#### Random Split

In the random split regression experiment, all cell lines and drugs have been seen during training. It best represents the application case of drug repurposing/data imputation, where both CLs and drugs are known yet specific combinations have no experimental data. Figure 2 summarizes the results in a radar chart, comparing model performances for different regression measures, where values further from the center indicate better performance. All models achieve similar results (MSE close to 1.00 and R^2^ *>* 0.87) and perform better than the naive DummyPredictor baseline. Interestingly, no DL approach significantly outperforms our simple neural network baseline SimpleNet in any of the tested metrics.

**Fig. 2.**
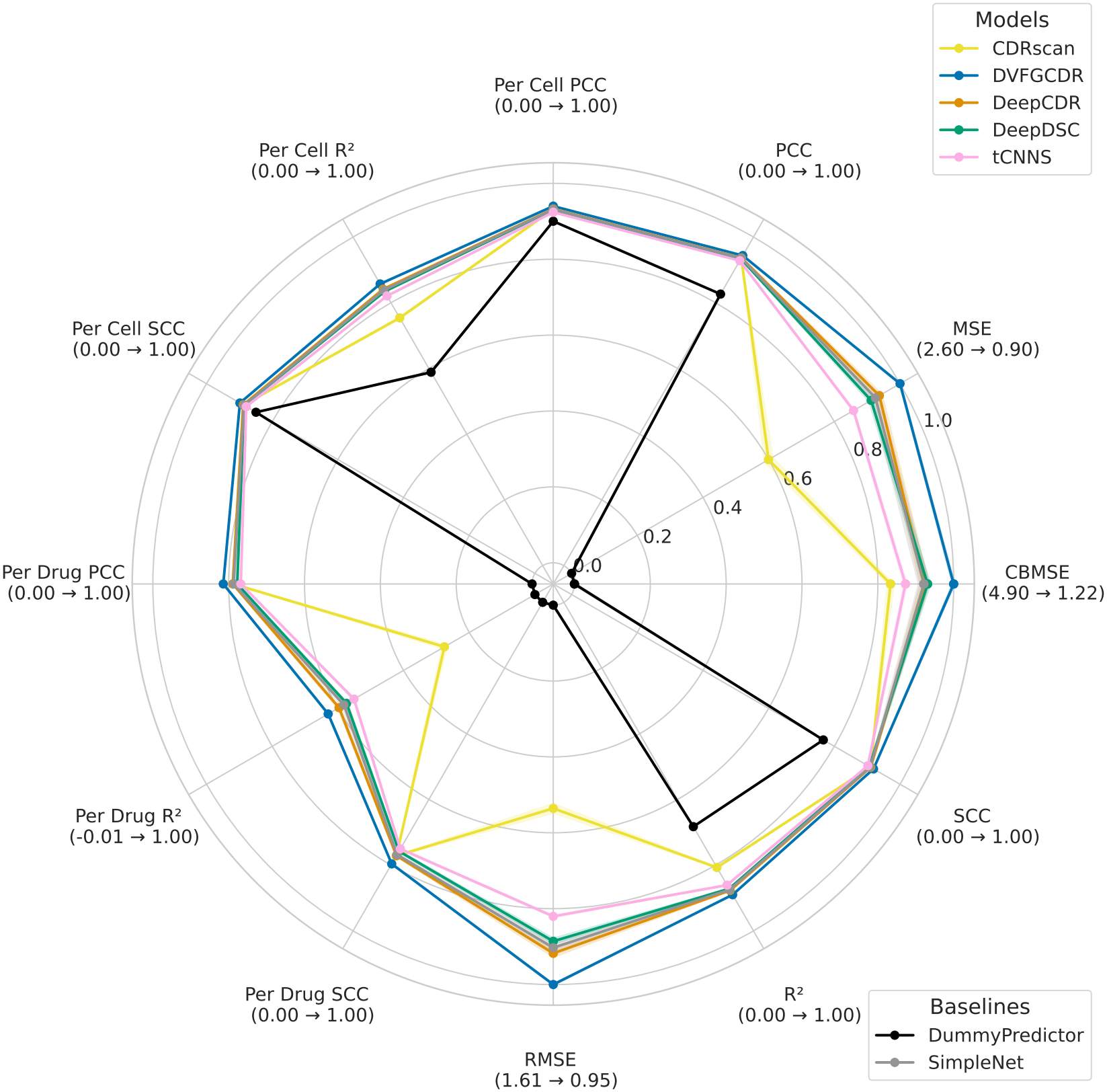
Radar chart of the random split regression experiment. Each axis corresponds to one evaluated performance metric, with the plotted value representing the mean across all 10 test sets of the 2×5 repeated cross validation; shaded regions indicate the standard error of the mean. Since metrics span different scales, all values were normalized to [0,1], unless all observed values for a metric already fell in this range (e.g., for correlation metrics). To ensure that greater distance from the center consistently indicates better performance, metrics for which lower values are better were inverted. The displayed range for each axis is shown beneath its metric name. The “Per Cell” and “Per Drug” prefixes indicate that performance was first computed within each cell/drug and then averaged across all cells/drugs for a given split. ((R)MSE – (root) mean squared error; CBMSE – class-balanced MSE; SCC/PCC – Spearman/Pearson correlation; R^2^ – coefficient of determination.)

When evaluating the performance “Per-Drug”, a decrease in both R^2^ (from above 0.85 to below 0.60 for most models) and correlation metrics (from above 0.90 to below 0.8 for most models) can be observed.

To contextualize our findings within the literature, we compared our results to previously reported RMSE values (cf. Supplement Table S42). Even though direct comparisons are impeded by differences in training and test data, as well as slight inaccuracies due to conversions between different log scales, some interesting observations can be made: Our performance results generally align with the results from the original publications of the methods. However, we found that baseline models and respective competitor methods tended to perform more strongly in our benchmarking environment than previously documented.

#### Cell-Blind Split

In the cell-blind split setting, we split the dataset by CLs for training, validation, and testing to assure evaluation on unseen CLs. The unseen CLs are a proxy for unseen patients to simulate predictions for novel patients in a clinical application. A summary of the results can be seen in the radar chart in Figure 3. Most models exhibit very similar performance and are not significantly better than the DummyPredictor baseline. Additionally, the simple neural network baseline performed the best in this scenario with an average MSE of 1.94 and R^2^ of 0.76 followed by DVFGCDR with an average MSE and R^2^ of 1.98 and 0.76. However, this difference is not statistically significant. Furthermore, the random forest approach MORGOTH performed similarly to the other models and was not significantly worse than any of the tested DL methods. In comparison to the random split experiments, the performance in the cell-blind experiments drops noticeably with MSE increasing from around 1.00 to 2.00 and R^2^ decreasing from around 0.87 to 0.75. This may indicate that generalization to unseen CLs is a more difficult task than memorizing CLs. Additionally, an increase in variance per model between the different splits can be observed by larger shadows in the radar chart and wider violins in the violin plots. This can be explained by the much smaller effective sample size compared to the random split experiments.

**Fig. 3.**
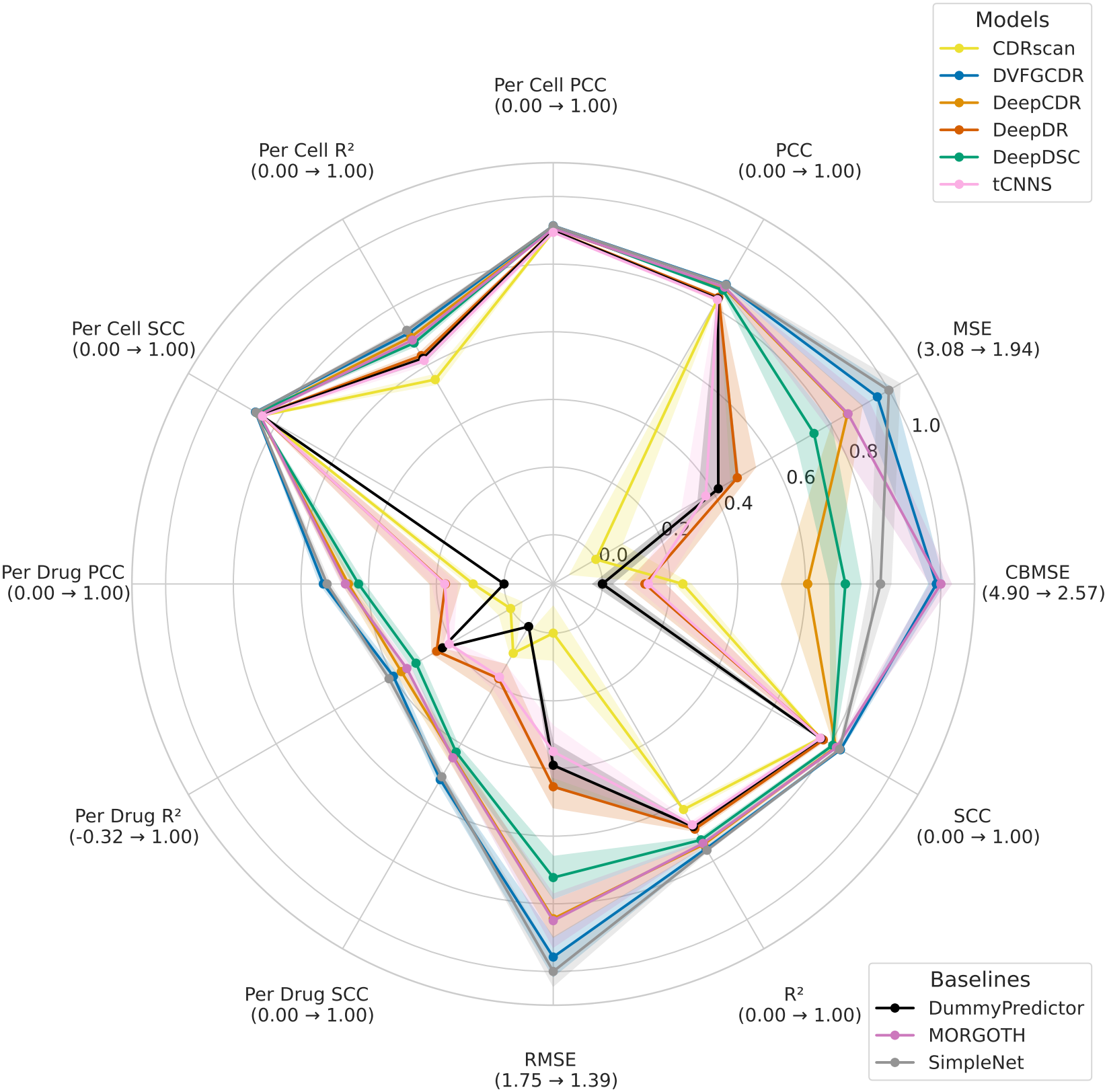
Radar chart of the cell-blind split regression experiment. Each axis corresponds to one evaluated performance metric, with the plotted value representing the mean across all 10 test sets of the 2×5 repeated cross validation; shaded regions indicate the standard error of the mean. Since metrics span different scales, all values were normalized to [0,1], unless all observed values for a metric already fell in this range (e.g., for correlation metrics). To ensure that greater distance from the center consistently indicates better performance, metrics for which lower values are better were inverted. The displayed range for each axis is shown beneath its metric name. The “Per Cell” and “Per Drug” prefixes indicate that performance was first computed within each cell/drug and then averaged across all cells/drugs for a given split. ((R)MSE – (root) mean squared error; CBMSE – class-balanced MSE; SCC/PCC – Spearman/Pearson correlation; R^2^ – coefficient of determination.)

In the “Per Drug” evaluation, we observe a notable discrepancy between performance measures computed across the whole test set compared to the per-drug evaluation (cf. Figure 4): R^2^ values, for example, drop from range 0.60-0.80 to below 0.25 for all tested models when evaluated per drug. In the best model (SimpleNet) most drugs score R^2^ values below 0.3. This drop follows the trend already observed in the random split experiments, but the effect is much more pronounced. In general, models tend to predict close to the mean IC_50_ of each drug which is indicative of their low R^2^ values, as consistently predicting the mean would result in an R^2^ of 0. Thus, most approaches seem to be capable to reconstruct responses within the drug-specific ranges. However, cell line ordering per drug is limited resulting in a drastically reduced SCC per drug (cf. Section ‘Interpreting Model Predictions’). This explains the similar performance to the DummyPredictor, which simply predicts the drug-specific mean, and overall poor performance.

**Fig. 4.**
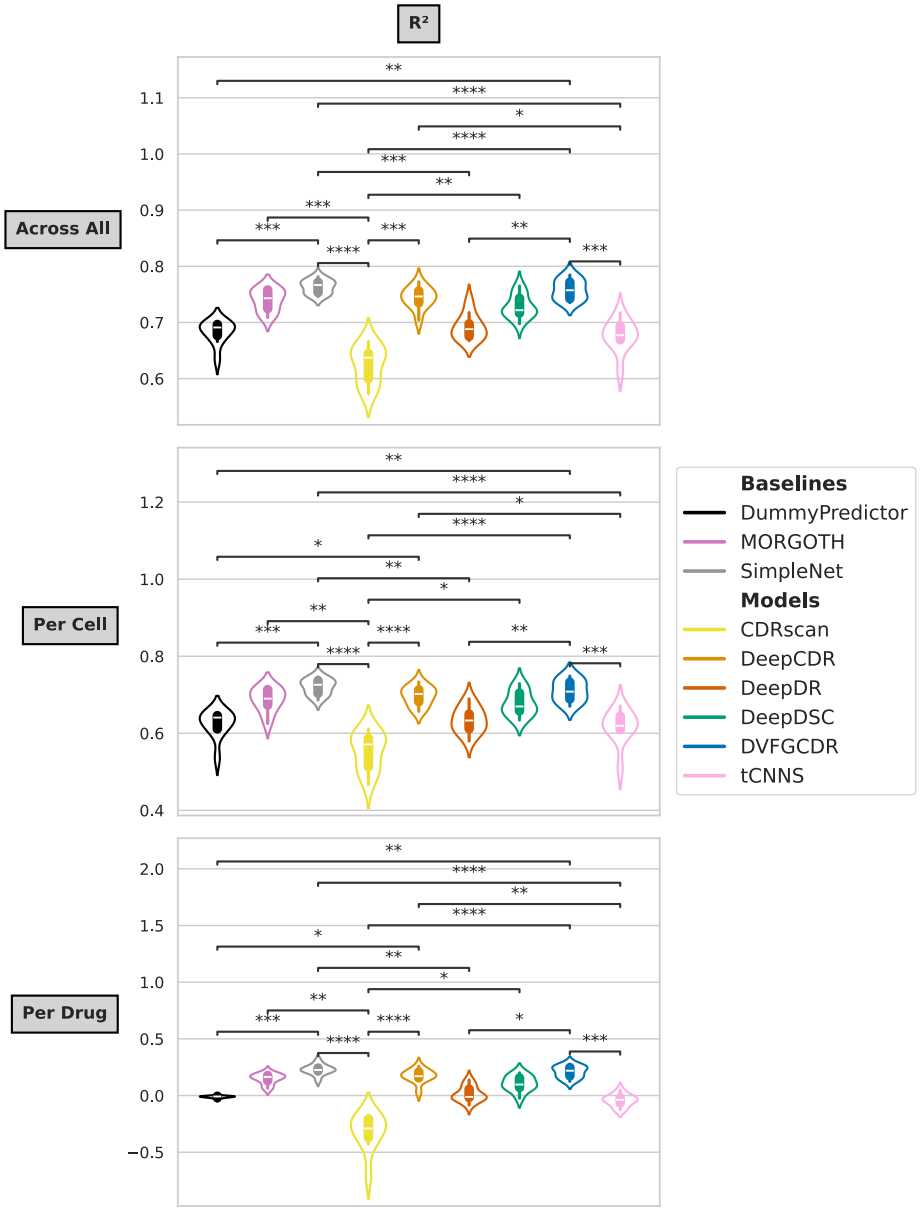
Violin plots of the R^2^ values of the tested models in the cell-blind split. Each violin consists of the performance metric computed on each of the 10 test sets of the 2×5 repeated cross validation, which denotes the “Across All” row. In the “Per Cell” and “Per Drug” rows the R^2^ is computed for each cell/drug in a split, which is then averaged over all cells/drugs of a split.

#### Drug-Blind Split

In the drug-blind split, we assure that data points containing a specific drug are only contained in the training set and not the validation or testing set, and vice versa. This setting represents the task to generalize to unseen compounds, and models the application in a drug discovery pipeline. In this experiment, the MSE of all models increases drastically to ranges 4-10 (compared to 1.00-1.25 for the random split) with R^2^ values below 0.4 (approx. 0.85 for random split) which can also be observed in the denser radar chart in Figure 5. While some models significantly outperform the DummyPredictor baseline, many do not. Given that in this scenario the DummyPredictor just predicts the overall mean IC_50_ from the training data and the violins of the better performing models still overlap with the violin of the DummyPredictor (cf. Figure S4), performance is poor in general. In line with previous results, the per-drug R^2^ values drop considerably, but this time are consistently far below 0, on average around -2.5. Despite this, the correlation between true and predicted values remains comparatively high, suggesting the models still recover the correct relative ordering of CLs, while failing to accurately capture the absolute magnitude. Overall, we conclude that, given the high error, all models fail to generalize to unseen drugs which makes the application of DSP models for the discovery of new anti-cancer compounds unrealistic.

**Fig. 5.**
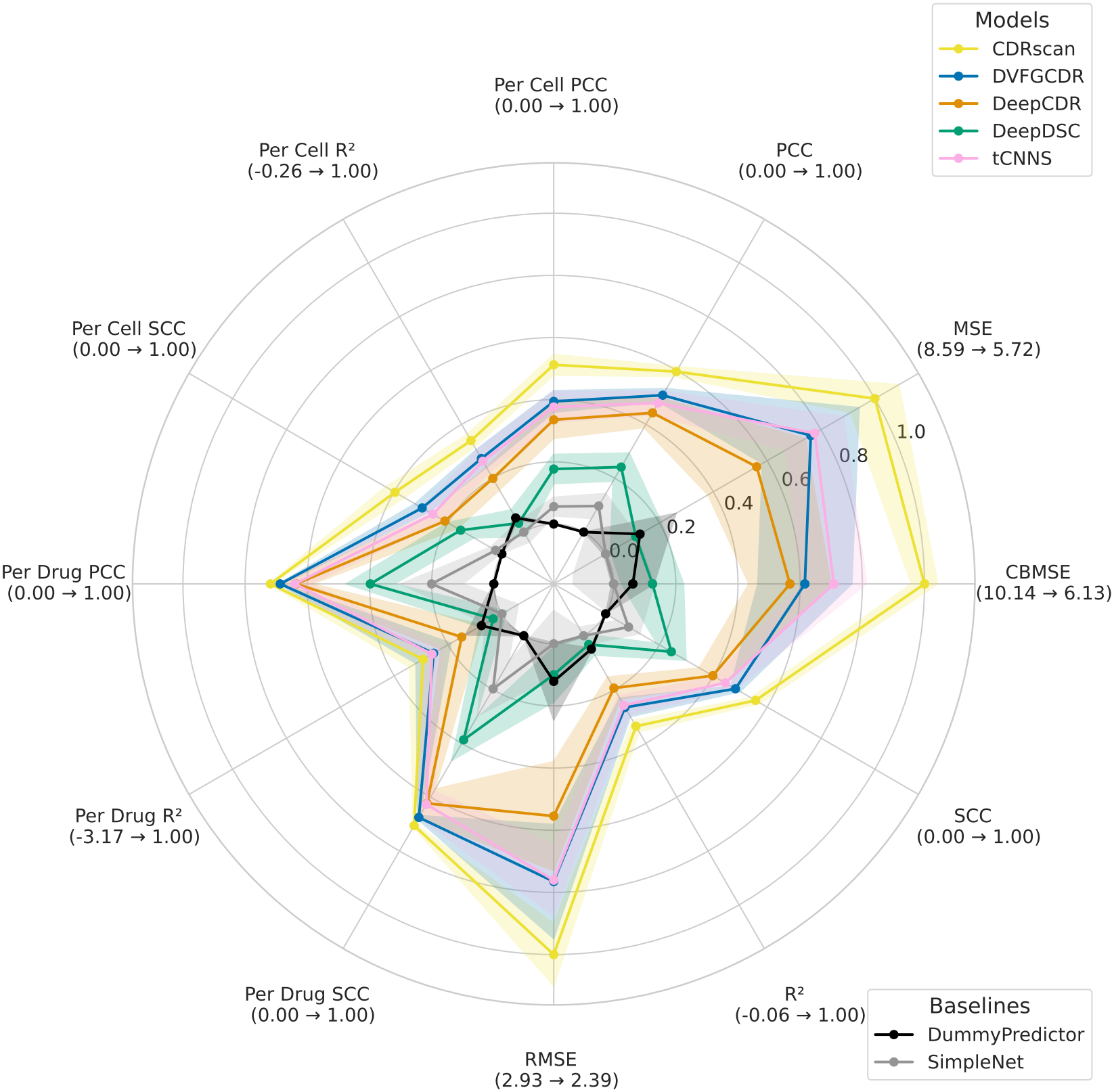
Radar chart of the drug-blind split regression experiment. Each axis corresponds to one evaluated performance metric, with the plotted value representing the mean across all 10 test sets of the 2×5 repeated cross validation; shaded regions indicate the standard error of the mean. Since metrics span different scales, all values were normalized to [0,1], unless all observed values for a metric already fell in this range (e.g., for correlation metrics). To ensure that greater distance from the center consistently indicates better performance, metrics for which lower values are better were inverted. The displayed range for each axis is shown beneath its metric name. The “Per Cell” and “Per Drug” prefixes indicate that performance was first computed within each cell/drug and then averaged across all cells/drugs for a given split. ((R)MSE – (root) mean squared error; CBMSE – class-balanced MSE; SCC/PCC – Spearman/Pearson correlation; R^2^ – coefficient of determination.)

### Classification Experiments

We trained the selected models that were proposed for classification in a binary classification task to determine which of the selected architectures works best. In the random and drug-blind settings, we observe similar patterns to the corresponding results in the regression section: no published DL model outperformed the simple neural network in the random setting and we notice overall poor performance in the drug-blind setting. Thus, we omit a detailed description here; the corresponding plots can be found in Supplement results section ‘Classification’. Briefly, across all scenarios, significant class imbalance (10.4% sensitive vs. 89.6% resistant) caused models to favour predicting the majority class (resistant). This resulted in high accuracy and specificity but substantially lower recall. Consequently, MCC, recall, and precision should be prioritized for evaluation, rather than accuracy or the AUROC curve.

In the cell-blind classification setting most models also show no significant differences. Further, both the tested random forest approach MORGOTH and the simple neural network SimpleNet once again are on par with the published DL methods (cf. Figure 6). In general, performance was poor with MCCs below 0.32, precision typically around 0.6, and recall below 0.25, for all tested approaches. The only exception is MORGOTH, which uses class weights during training to increase the importance of the minority class, trading a slight decrease in precision (0.40) for an increase in recall (0.48) and MCC (0.366). This method shows a lower precision but higher recall resulting in an overall improved MCC. Yet, the improvement was statistically significant only compared to MOLI, not the other approaches.

**Fig. 6.**
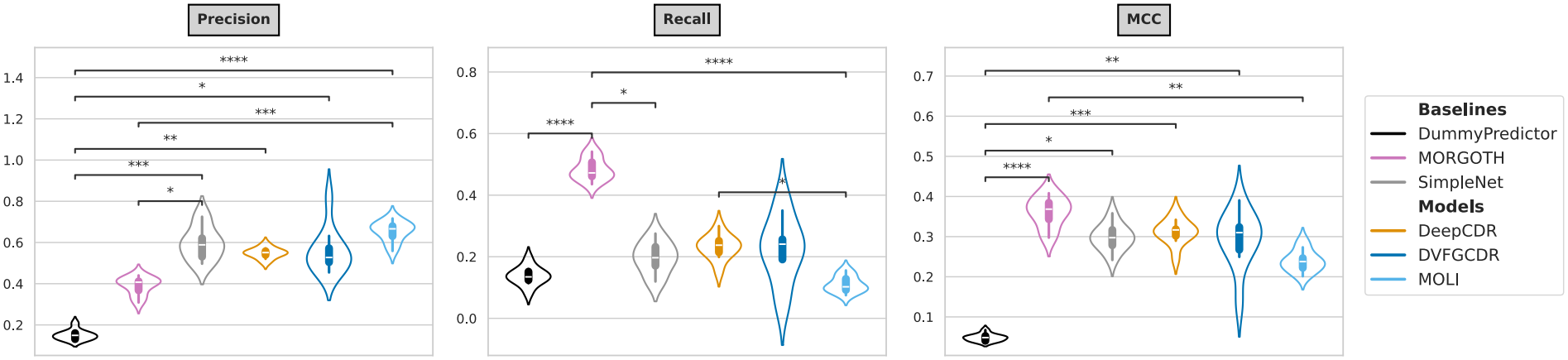
Violin plots of the Matthews correlation coefficient (MCC), precision, and recall values of the evaluated models in the classification cell-blind split. Each violin consists of the performance metric computed on each of the 10 test sets of the 2×5 repeated cross validation.

### Drug Representation Analysis

The majority of the models we tested are multi-drug architectures that rely on drug representations. The collapsed performance in the drug-blind setting indicates that the representations used within these methods may not be sufficiently informative. Therefore, we investigated whether changing the drug representations could improve performance in the cell- and drug-blind settings. To this end, we used the best architecture from the cell-blind experiments, SimpleNet, and extended it to use different drug representations as inputs: one-hot encodings of the drugs, Morgan fingerprints (62; 37), MACCS-keys, MoLFormer (65) embeddings (zero-shot and fine-tuned), graph-based representation with graph neural network generated embeddings based on the drug encoding in DeepCDR, and RDKit-descriptors (37). Note that MolFormer was pretrained on the complete PubChem database, and the drugs investigated in this study were therefore likely included in the pretraining corpus. Consequently, our test set drugs influenced the embedding space, implying leakage of structural information that affects the drug-blind scenarios. However, since these experiments aim to model a drug discovery setting, and using unlabelled test compounds for pretraining is common practice in drug discovery research (70), we considered this acceptable. We found that none of the tested representations affect model performances in a task-relevant manner (cf. Supplement Section ‘Drug Representation Analysis’), supporting similar findings in previous benchmarking efforts for toxic endpoint prediction (63). In the cell-blind experiment, the single-drug baseline MORGOTH (no drug features at all) has comparable performance to all tested drug representations (cf. Figure 7) and the slight performance differences likely stem from the generally slightly better performance of SimpleNet observed in the cell-blind regression experiment rather than an advantage of using drug representations. Moreover, one-hot encoding the drug identifiers is on par with all other drug representations, further reinforcing this interpretation. In the drug-blind experiments, in which the choice of representation should matter most, we could not observe a distinct difference between them. Consequently, we conclude that for DSP the use of drug representations does not improve model performance.

**Fig. 7.**
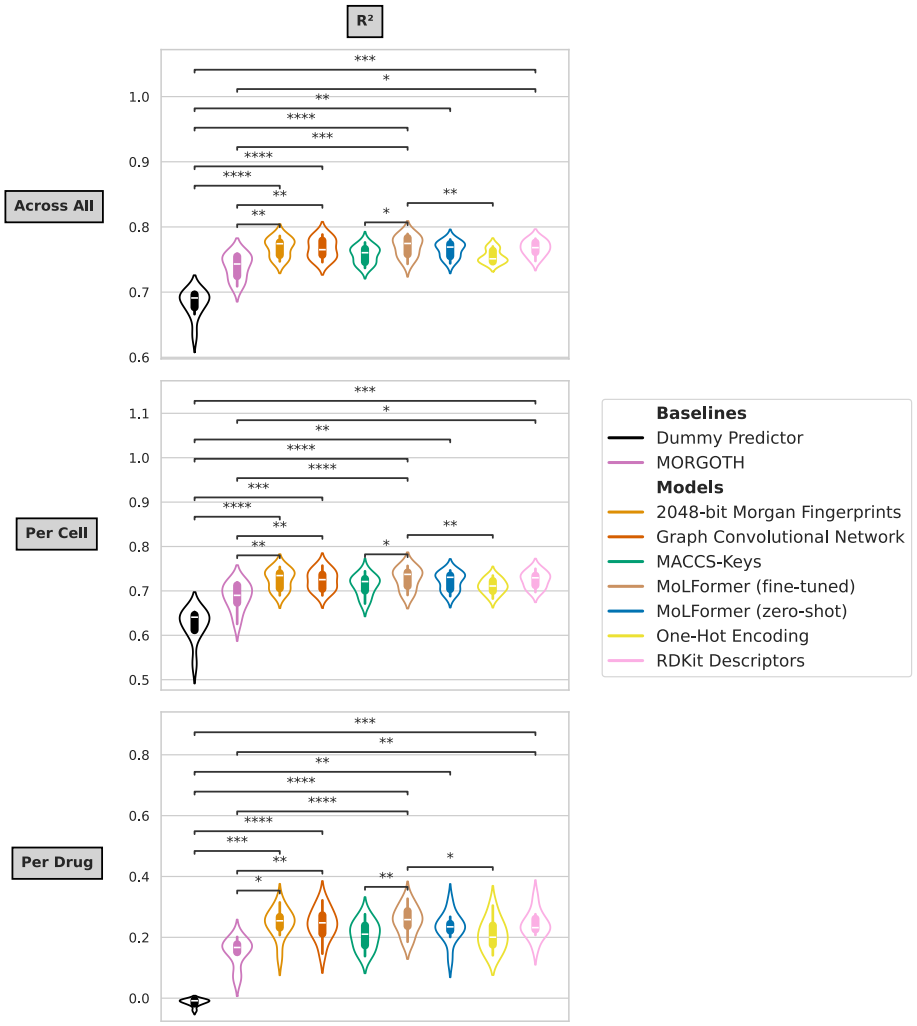
Violin plots of the R^2^ values of the tested drug representations in the cell-blind split. All representations are tested in an adapted version of the feedforward neural network baseline SimpleNet. Each violin consists of the performance metric computed on each the 10 test sets of the 2×5 repeated cross validation, which denotes “Across All” row. In the “Per Cell” and “Per Drug” rows the R^2^ is computed for each cell/drug in a split, which is then averaged, and the violin consists of the 2×5 splits means.

### Interpreting Model Predictions

In the cell-blind and drug-blind settings, we noted a discrepancy between error and ranking metrics: in the cell-blind setting, we observe low error but comparatively poor ranking, and, conversely, in the drug blind setting, we observe high error but preserved ranking. We investigated this behaviour and identified two possible explanations supported by the data:

- Each drug in GDSC is screened within a specific, drug-dependent concentration range. Since the IC_50_ is inherently concentration-dependent, this introduces a systematic correlation across drugs in the dataset (cf. plot S16 in the Supplement) that is unrelated to any shared biological mechanism. This phenomenon has also been previously reported by Bernett et al. (7), Codicè et al (15) and Rolli et al. (64). We attribute the observed discrepancy between low error and comparatively poor ranking to the fact that, although the drug (and thus its concentration range) is seen during training, a given test CL position within the general sensitivity ordering has not been observed. Consequently, the model partially fails to correctly rank cell lines (ranking difficulty), while its predictions still fall within the correct, drug-specific concentration range that has been observed (low error).
- We noted that CLs exhibit a general sensitivity tendency (cf. plot S15 in Supplement), i.e., CLs tend to be either sensitive or resistant to the majority of drugs. We observe that there is a strong association with tissue type (cf. plot S17), i.e. there is a high correlation between CLs growing in suspension and them having a general higher sensitivity. Literature suggests that another likely factor is proliferation rates (27; 25) which might be linked to tissue type. This sensitivity tendency suggests that ranking will be preserved, even for new drugs. Thus, we argue that in the drug-blind setting, we observe a high error since the concentration range of the new drug is unknown, while the ranking can be recovered since all cell lines have been seen.

The random split results support both interpretations. In this setting, the general sensitivity ordering of all cell lines and the concentration ranges of all drugs are observed during training, which results in comparatively stronger performance in all metrics. Based on these observations, we suggest future work investigate whether these patterns can be adjusted for through varying sensitivity metrics or growth-rate-normalized sensitivity values. We further agree with prior calls for benchmarking against meaningful baselines (15; 7; 72). In addition, we recommend that future work systematically report multiple complementary metrics (capturing both ranking and error), evaluated additionally per cell line and per drug. We believe that these detailed evaluation steps will help guide model development towards meaningful progress in performance for the respective applications.

## Discussion

In this manuscript, we performed a systematic benchmarking of seven DL approaches for DSP developed in the past decade. Across all tested experimental settings (classification/regression, random/cell-blind/drug-blind) the vast majority of approaches show similar performance, despite architectural differences and varying cell line/drug features. In addition, none of the approaches is superior to a simple neural network or random forest baseline in a statistically relevant fashion. Our drug representation experiments show that none of the commonly used drug representations outperforms a simple one-hot encoding or models that do not use drug features at all. Lastly, our analyses suggest that model predictions are strongly influenced by two dataset properties, i.e., cell line sensitivity tendencies and drug concentration ranges, instead of drug- and cell line-specific sensitivity patterns.

With these findings, our benchmarking calls into question two commonly assumed notions on how to best model DSP: First, the superiority of DL over conventional ML. And second, the superiority of multi-drug over single drug-models.

### Limitations of this study

Most of the investigated models are older than 2020 (cf. Table 2). Attempts to include more architectures from recent years were impeded by the lack of available code and information needed to reproduce the work. For several included models, source code was also unavailable, necessitating re-implementation from descriptions, which may introduce slight differences compared to the original methods.

Due to the high runtime of running a repeated CV with hyperparameter tuning for all investigated architectures and settings (up to a week for one architecture and setting), our benchmarking was conducted solely on the GDSC database. However, findings by Bernett et al. suggest that while absolute performances may differ across sources, the relative differences among the models remain consistent (7).

Validating models on public benchmarks as performed in this and similar benchmarks inherently risks overfitting of architecture including hyperparameters to dataset-specific artifacts (45). Unbiased validation therefore requires independent datasets with hidden labels, similar to the DREAM Challenges (51; 16). We propose extending this concept beyond fixed competitions into a continuous evaluation framework, enabling ongoing assessment of novel methods without temporal constraints.

### Future Work

Our findings underscore that future research should focus on identifying and addressing the causes of poor predictive performance rather than the development of complex ML architectures. This is also a prerequisite to achieve translation, e.g., to the single-cell patient level, as aimed for in recent DSP methods employing domain adaptation strategies to overcome the cell line to patient shift. The recently reported failure of such models (8) is consistent with our results: as long as bulk DSP remains unresolved, applications relying on bulk data are fundamentally limited. Thus, meaningful progress requires first overcoming these foundational bottlenecks, potentially through improved data curation, alternative sensitivity metrics, more informative drug representations, more comprehensive evaluation or the integration of previously unmodeled biological mechanisms.

Besides performance, other factors for ML trustworthiness (42) should be considered for model development as well, e.g., interpretability or reliability. For instance, interpretability allows researchers to identify the biological features driving a prediction (42), while reliability involves the ability to quantify prediction uncertainty to ensure safe decision-making, e.g., through methods like conformal prediction (74; 40).

Complementing these model-centric improvements, another area of enhancement in DSP could be the use of alternative sensitivity measures. Most existing DSP methods rely on IC_50_ or AUC values. However, both measures are not comparable between drugs due to variability in (screened) concentration ranges (40), which impedes their use for drug recommendation or prioritization as required in personalized medicine applications. The recently proposed CMax viability addresses this specific limitation by enabling across-drug comparability (40). However, while CMax resolves concentration dependency, it does not directly account for the cell line sensitivity tendency we observed, putatively driven by proliferation rates. Distinct from concentration normalization, removing this confounding factor requires growth rate-adjusted metrics as suggested by Hafner et al. (27), which is contingent on the availability of initial cell count measured directly prior to drug exposure or the division time of the cell line. While changing the response measure may not alleviate all challenges regarding predictive performance, adopting metrics that address both concentration bias and growth rate confounding could substantially improve the practical applicability of resulting models for personalized treatment recommendation.

To conclude, we have shown that in the past decade, there was little progress in model performance, especially in experiments without leakage of CL or drug information. To advance the field for personalized medicine and drug discovery applications, we recommend reporting multiple complementary error and ranking metrics evaluated at both the cell line and drug level, alongside further investigation into alternative drug sensitivity metrics.

## Data availability

All used datasets for model training can be found in https://doi.org/10.5281/zenodo.25182324. The code for the benchmarking framework is available at https://gitlab.gwdg.de/lenhof_lab/dsp-benchmarking-paper.

## Author contributions statement

K.L. conceived the study. K.L., L.-M. R., L.E., and L.H. designed the study. L.H. implemented the methods and conducted the experiments. Z.B. contributed the drug representation ablation experiments. L.H. provided the initial draft of the manuscript. L.H., L.E, K.L., and L.-M. R. wrote and edited the manuscript. A.V., and T.B. reviewed and edited the manuscript. K.L. supervised the study. All authors analyzed and interpreted the data and results.

## Acknowledgments

L.H. is supported by the Ph.D. program “Genome Science” - International Max Planck Research School. The foundations of this study were established during L.H. Master’s thesis under the supervision of K.L. and A.V.

## Data preperation

As stated in the Methods section we employed the GDSC2 (release 8.5) database. We obtained the raw dose response matrices and then used the gdscIC50 R package (73) (version 0.99.4) to normalize the data and perform curve fitting. Dose response experiments with less than five tested concentrations and solutions with a RMSE above 0.3 were discarded. The IC_50_ for each cell line-drug pair was derived from this curve. Gene expression values were obtained from https://www.cancerrxgene.org/downloads/bulk_download. Copy number alteration, mutation, and methylation data was downloaded from https://www.cancerrxgene.org/gdsc1000/GDSC1000_WebResources/Home.html. Mutations were encoded as binary vectors, where any mutation occurring in a specific gene was classified as 1, and 0 if no mutation was present. The so-called cancer features are a combination of known cancer-specific genomic mutations and copy number alterations. We fetched the CSV files from the GDSC website at https://www.cancerrxgene.org/features. The full drug list was downloaded from https://www.cancerrxgene.org/compounds as a CSV-file. From this file, we obtained Simplified Molecular Input Line Entry System (SMILES) strings, which were used to generate all drug representations used in the selected models. Model-specific input features are explained in the respective model sections. Due to mergers of the GDSC with the DepMap Portal^1^ and Cell Model Passports^2^ the CancerRxGene website has been recently deprecated. To ensure reproducibility, our final dataset is available at https://doi.org/10.5281/zenodo.25182324.

### Finding Maximum Set of Cell Lines *×* Drugs

To determine the maximum subset of cell lines and drugs where a drug response is available for each cell line and drug combination, we used an integer linear program (ILP). As input, we construct a bipartite graph *G* = (*C, D, E*) with two sets of nodes, i.e., the cell lines *C* and the drugs *D*, which are connected via a set of edges *E*. Two nodes *c* ∈ *C* and *d* ∈ *D* are connected via an edge if drug *d* was tested on cell line *c*. In this case, the respective entry *A*_*cd*_ of the adjacency matrix *A* ∈ *{*0, 1*}*^|*C*|*×*|*D*|^ will be 1, and 0 otherwise. For the ILP, we define three decision variables, i.e.,

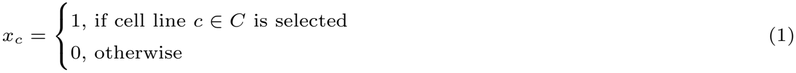

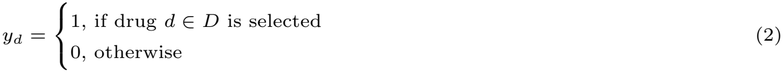

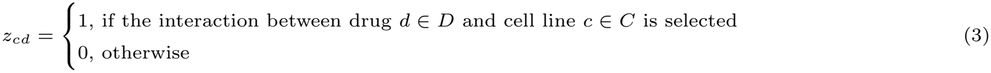

Finally, we want to select the maximum number of samples, i.e., drug-cell line pairs. Thus, our objective function is maximizing the number of selected interactions between drugs and cell lines:

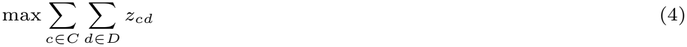

To ensure that *z*_*cd*_ is only 1 iff the cell line *c* is selected and the drug *d* is selected, we add the following constraint:

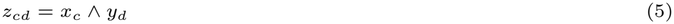

However, since this is not a linear function, we have to linearize this constraint, leading to the following three constraints:

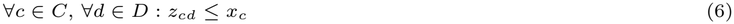

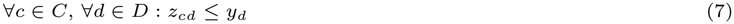

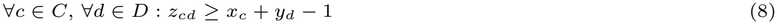

Moreover, we add a constraint to ensure that a cell line *c* and a drug *d* can only be selected simultaneously if there is an edge between them (*A*_*cd*_ = 1), i.e., if *d* was tested on *c*:

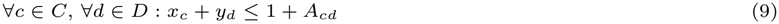

The ILP was solved using CP-SAT of OR-Tools (version 9.13) by Google (59).

### Experimental Environment

Experiments were run on NVIDIA A40 GPUs on an Ubuntu version 13.3.0 multi-GPU server. Code was executed inside a docker container based on the pytorch/pytorch:2.1.0-cuda12.1-cudnn8-devel docker image^3^ with the following packages and package versions:

**Table S1.** Python packages and package versions used in this work.

| Package Name | Version |
|---|---|
| deepchem | 2.8.0 |
| dgl | 2.1.0 |
| huggingface-hub | 0.36.2 |
| keras | 3.12.1 |
| lightning | 2.6.1 |
| lightning-utilities | 0.15.3 |
| matplotlib | 3.10.9 |
| numpy | 1.26.0 |
| optuna | 4.8.0 |
| optuna-integration | 4.8.0 |
| pandas | 2.3.3 |
| pydantic | 2.13.3 |
| pydantic_core | 2.46.3 |
| pytorch-lightning | 2.6.1 |
| rdkit | 2026.3.1 |
| scikit-learn | 1.7.2 |
| scikit-posthocs | 0.12.0 |
| scipy | 1.15.3 |
| seaborn | 0.13.2 |
| smiles-encoder | 0.1.0 |
| statannotations | 0.7.2 |
| statsmodels | 0.14.6 |
| tensorboard | 2.20.0 |
| tensorboard-data-server | 0.7.2 |
| tensorflow | 2.21.0 |
| torch | 2.1.0 |
| torch-geometric | 2.7.0 |
| torch-scatter | 2.1.2+pt21cu121 |
| torch-sparse | 0.6.18+pt21cu121 |
| torchaudio | 2.1.0 |
| torchdata | 0.11.0 |
| torchelastic | 0.2.2 |
| torchmetrics | 1.9.0 |
| torchvision | 0.16.0 |
| transformer | 4.49.0 |

### Evaluation Metrics

In the following, we define the metrics used throughout this work: the Pearson correlation coefficient (PCC), the Spearman correlation coefficient (SCC), the (root) mean squared error ((R)MSE), the coefficient of determination *R*^2^, and class-balanced mean squared error (CBMSE). Throughout, *n* denotes the number of test samples, *y*_*i*_ the true continuous value and *ŷ*_*i*_ the predicted value for sample *i*. The respective means are given by 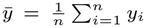 and 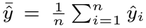. The binary class, i.e., 0 (‘resistant’) or 1 (‘sensitive’), of sample *i* is denoted by *c*_*i*_ and the corresponding predicted class is 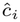. The regression metrics used in this study are defined as follows:

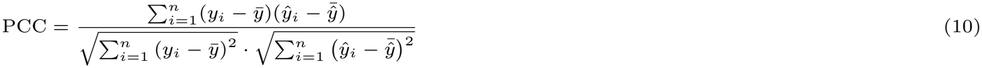

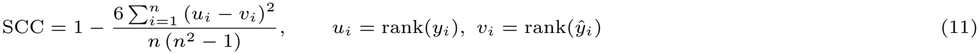

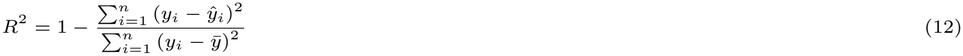

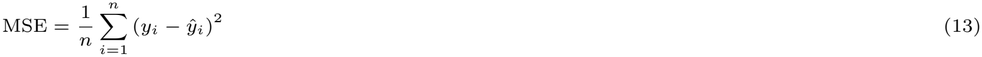

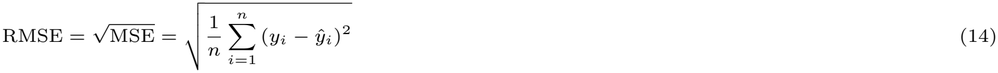

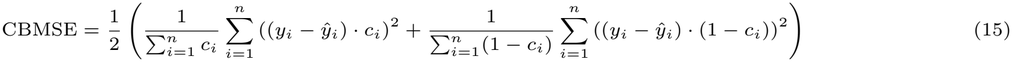

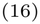

For later in-depth per drug regression analyses we employ the Z-score to determine how far the mean IC_50_ of a specific drug differs from the mean IC_50_ of all drugs. Here, *x* denotes the mean IC_50_ of a drug, *µ* is the mean IC_50_ of all drugs and *σ* corresponds to the standard deviation of the dataset, such that the Z-score is defined as:

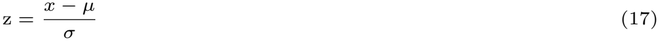

For the classification metrics, i.e, accuracy, specificity, precision, recall, and the Matthews correlation coefficient (MCC), we define the usual confusion-matrix quantities:

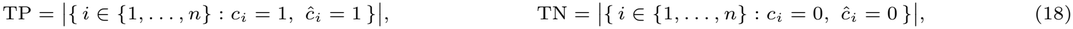

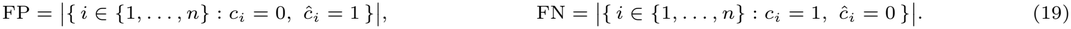

The different classification metrics are defined by:

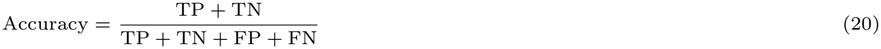

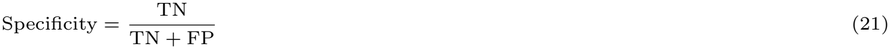

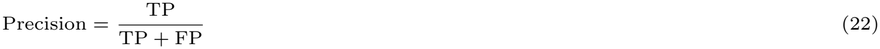

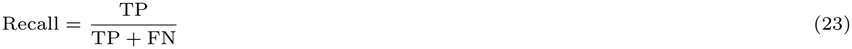

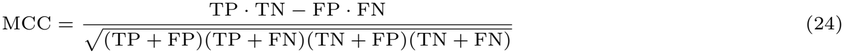

### Deep Learning Models

In the following we list the found deep learning approaches in drug sensitivity prediction.

**Table S2.**
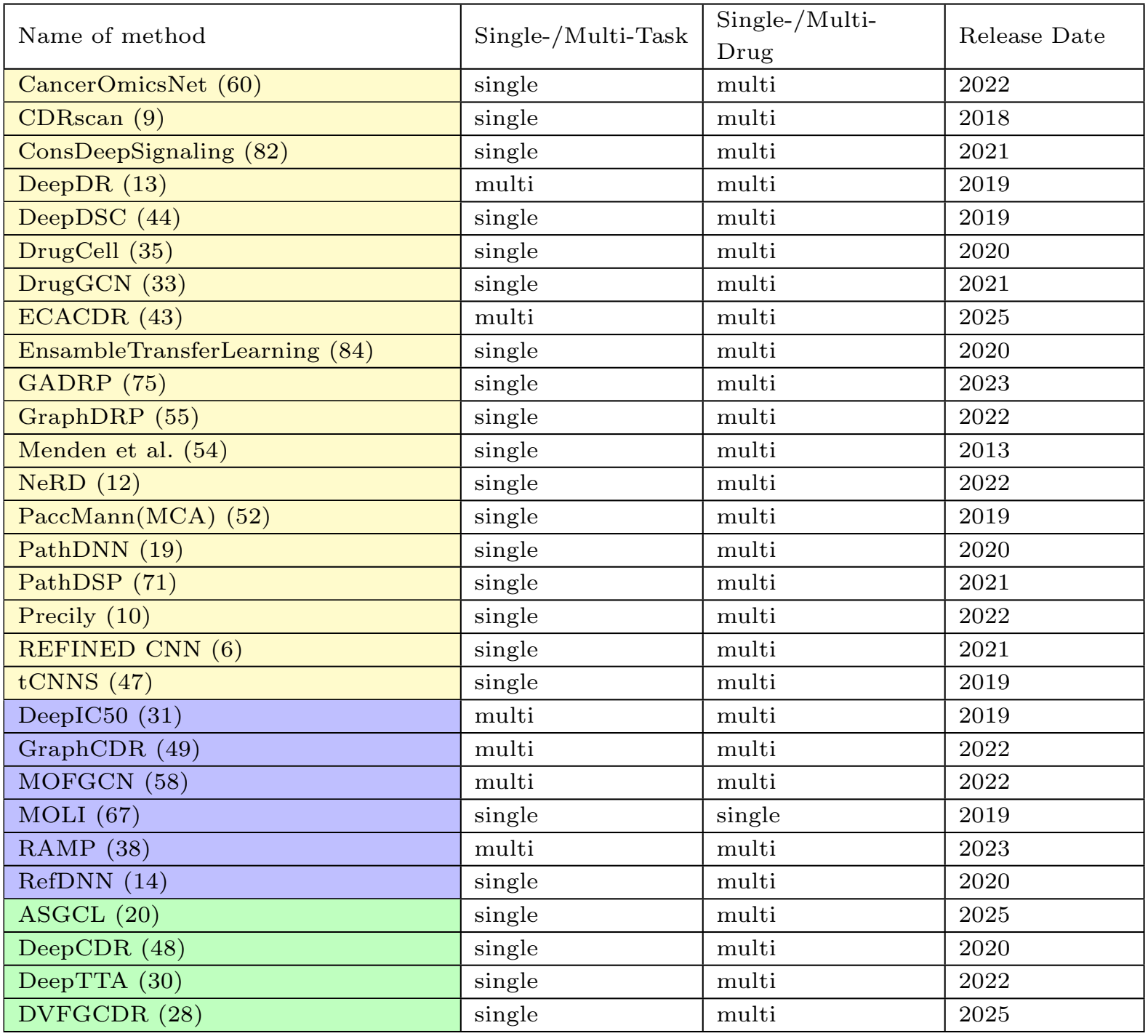
Non-exhaustive list of found deep learning approaches in drug sensitivity prediction and their architectural classes according to our multi-dimensional classification scheme. Models are colored yellow for regression, blue for classification, and green if they are proposed for both.

| Name of method | Single-/Multi-Task | Single-/Multi-Drug | Release Date |
|---|---|---|---|
| CancerOmicsNet (60) | single | multi | 2022 |
| CDRscan (9) | single | multi | 2018 |
| ConsDeepSignaling (82) | single | multi | 2021 |
| DeepDR (13) | multi | multi | 2019 |
| DeepDSC (44) | single | multi | 2019 |
| DrugCell (35) | single | multi | 2020 |
| DrugGCN (33) | single | multi | 2021 |
| ECACDR (43) | multi | multi | 2025 |
| EnsambleTransferLearning (84) | single | multi | 2020 |
| GADRP (75) | single | multi | 2023 |
| GraphDRP (55) | single | multi | 2022 |
| Menden et al. (54) | single | multi | 2013 |
| NeRD (12) | single | multi | 2022 |
| PaccMann(MCA) (52) | single | multi | 2019 |
| PathDNN (19) | single | multi | 2020 |
| PathDSP (71) | single | multi | 2021 |
| Precily (10) | single | multi | 2022 |
| REFINED CNN (6) | single | multi | 2021 |
| tCNNS (47) | single | multi | 2019 |
| DeepIC50 (31) | multi | multi | 2019 |
| GraphCDR (49) | multi | multi | 2022 |
| MOFGCN (58) | multi | multi | 2022 |
| MOLI (67) | single | single | 2019 |
| RAMP (38) | multi | multi | 2023 |
| RefDNN (14) | single | multi | 2020 |
| ASGCL (20) | single | multi | 2025 |
| DeepCDR (48) | single | multi | 2020 |
| DeepTTA (30) | single | multi | 2022 |
| DVFGCDR (28) | single | multi | 2025 |

### Model Implementation and Hyperparameters

#### Baseline Models

In the following, we provide details regarding the implementation and hyperparameters of all methods benchmarked in this manuscript. The brackets after the model name denote (1) whether the model can be used for regression, classification, or both, (2) whether it is a single- or multi-drug model, and (3) whether it is a single- or multi-task model.

##### SimpleNet (both, multi-drug, single-task)

As described in Methods, SimpleNet acts as a basic feed forward neural network baseline. It was evaluated in every scenario as it works for both, regression and classification. To this end, the regression model is adjusted by changing the loss function to binary cross entropy (BCE) and adding a sigmoid layer after the output for classification. The SimpleNet architecture was implemented using the hyperparameters shown in Table S3 and S4.

**Table S3.** Overview of the general hyperparameters selected for the SimpleNet.

| **Hyperparameter** | **Value** |
|---|---|
| Loss Function | MSE (regression) / BCE (classification) |
| Optimizer | Adam |
| Learning Rate | 0.001 |
| Batch Size | 64 |
| Early Stopping | yes |
| Patience | 10 |
| Min Delta | 0 |
| Max. Epochs | 100 |

**Table S4.** Overview of the layers of the SimpleNet model.

| **SimpleNet** |  |
| **Layer/Function Type** | **(In, Out)-Nodes** |
|---|---|
| Linear Layer | (17675, 2000) |
| ReLU | - |
| Linear Layer | (2000, 1000) |
| ReLU | - |
| Linear Layer | (1000, 1) |
| Sigmoid (classification) | - |

##### MORGOTH (both, single-drug, multi-task)

The MORGOTH random forest was only employed in the regression and classification cell-blind experiments as it is a single-drug model (see explanation in Deep Learning Models). The averaged hyperparameters are listed in Table S5.

**Table S5.** Overview of the general hyperparameters found for MORGOTH which are averaged over the tested drugs in the original work.

| **Hyperparameter** | **Value** |
|---|---|
| Number of Trees | 400 |
| Min. Number of Samples | 15 |
| Max. Depth | 20 |
| Lambda | 0.25 |

#### Selected Deep Learning Models

In the following we describe our re-implementations of the deep learning models investigated in this study. To increase transparency, we label hyperparameters that were defined in the specific publication in black, hyperpameters that were only found in a mentioned GitHub repository in blue, and missing hyperparameters for which we chose default hyperparameters (either common values or averaged hyperparameters from all selected models) in red. When certain layer names are colored, this means that all hyperparameters for this layer are taken from the respective source. If parameters were undefined, the default PyTorch values were used (according to v2.7.0 documentation).

##### CDRscan (regression, single-drug, single-task)

Published in 2018 by Chang et al., Cancer Drug Response profile scan (CDRscan) (9) is an architecture that is unique in its approach of using five submodels (*master, fully connected, shallow, unified*, and *tanh*) that slightly differ in their convolutional subnetwork structures, but all predict the IC_50_ from the same input features, which are then averaged to produce the final output of the model. CDRscan uses PaDEL-descriptors (69; 53; 78; 81) to generate 3,072-bit molecular fingerprints as drug features and binary encoded mutation status as CL features. Apart from one subnetwork (unified), which concatenates both input feature vectors and processes them with a unified convolutional encoder, all other submodels use two separate convolutional networks to generate latent representations of the CL and drug features before a prediction head computes the IC_50_ from their concatenation. Since no code was publicly available, we based our implementation on the published paper (9) and its linked appendix, in which all hyperparameters necessary to create the five submodels were defined. However, we could not find information on the learning rate. Therefore, we chose the average learning rate of all other multi-drug models employed in this work (0.0005) for the untuned experiments. CDRscan was originally trained using mutation position data from the Cancer Cell Line Project (CCLP) (23) in 567 cancer-associated genes defined in the Cancer Gene Census (CGC) (68), resulting in a 28,328-bit vector encoding each possible mutation position in this set of genes, whereas we employed GDSC data exclusively, resulting in an 18,847-bit mutation input vector, which leads to different flattened sizes after convolutions and required changes to some linear layer sizes. The hyperparameters for all models such as the learning rate and optimizer are listed in Table S6, and for information on layers and hyperparameters of each subnetwork, please consult Table S7 -S11. We trained and evaluated CDRscan in all regression experimental settings (random, cell-blind, drug-blind) as it is a multi-drug, single-task approach that was proposed for regression.

**Table S6.** Overview of the general hyperparameters found or selected for CDRscan.

| **Hyperparameter** | **Value** |
|---|---|
| Max. Epochs | 500 (Fully Connected Model) / 250 (All Other) |
| Batch Size | 64 |
| Optimizer | Adam |
| Learning Rate | 0.0005 |
| Loss Function | RMSE |
| Early Stopping | yes |
| Patience | 20 |
| Min Delta | 0 |

**Table S7.**
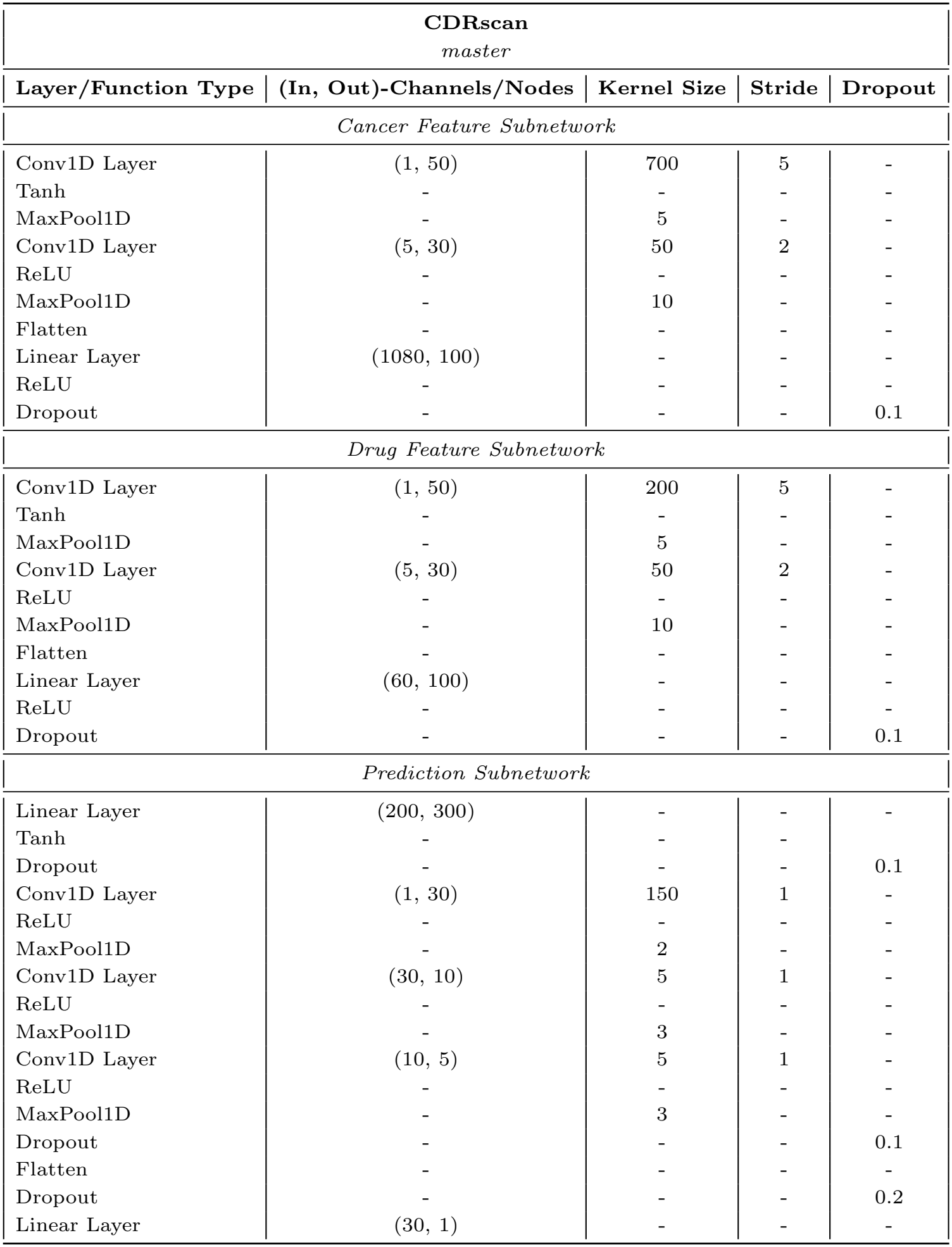
Hyperparameters of one of the five submodels of CDRscan: the *master* model.

**Table S8.** Hyperparameters of the one of the five submodels of CDRscan: the *fully connected* model.

| **CDRscan** |  |  |  |  |
| *fully connected* |  |  |  |  |
| **Layer/Function Type** | **(In, Out)-Channels/Nodes** | **Kernel Size** | **Stride** | **Dropout** |
|---|---|---|---|---|
| *Cancer Feature Subnetwork* |  |  |  |  |
| Conv1D Layer | (1, 50) | 700 | 5 | - |
| Tanh | - | - | - | - |
| MaxPool1D | - | 5 | - | - |
| Conv1D Layer | (5, 30) | 50 | 2 | - |
| ReLU | - | - | - | - |
| MaxPool1D | - | 10 | - | - |
| Flatten | - | - | - | - |
| Linear Layer | (1080, 100) | - | - | - |
| ReLU | - | - | - | - |
| Dropout | - | - | - | 0.1 |
| *Drug Feature Subnetwork* |  |  |  |  |
| Conv1D Layer | (1, 50) | 200 | 5 | - |
| Tanh | - | - | - | - |
| MaxPool1D | - | 5 | - | - |
| Conv1D Layer | (5, 30) | 50 | 2 | - |
| ReLU | - | - | - | - |
| MaxPool1D | - | 10 | - | - |
| Flatten | - | - | - | - |
| Linear Layer | (60, 100) | - | - | - |
| ReLU | - | - | - | - |
| Dropout | - | - | - | 0.1 |
| *Prediction Subnetwork* |  |  |  |  |
| Linear Layer | (200, 300) | - | - | - |
| Tanh | - | - | - |  |
| Dropout | - | - | - | 0.1 |
| Conv1D Layer | (1, 30) | 150 | 1 | - |
| ReLU | - | - | - | - |
| MaxPool1D | - | 2 | - | - |
| Conv1D Layer | (30, 10) | 5 | 1 | - |
| ReLU | - | - | - | - |
| MaxPool1D | - | 3 | - | - |
| Conv1D Layer | (10, 5) | 5 | 1 | - |
| ReLU | - | - | - | - |
| MaxPool1D | - | 3 | - | - |
| Dropout | - | - | - | 0.1 |
| Flatten | - | - | - | - |
| Linear Layer | (30, 40) | - | - | - |
| ReLU | - | - | - | - |
| Dropout | - | - | - | 0.2 |
| Linear Layer | (40, 10) | - | - | - |
| ReLU | - | - | - | - |
| Dropout | - | - | - | 0.2 |
| Linear Layer | (10, 1) | - | - | - |

**Table S9.**
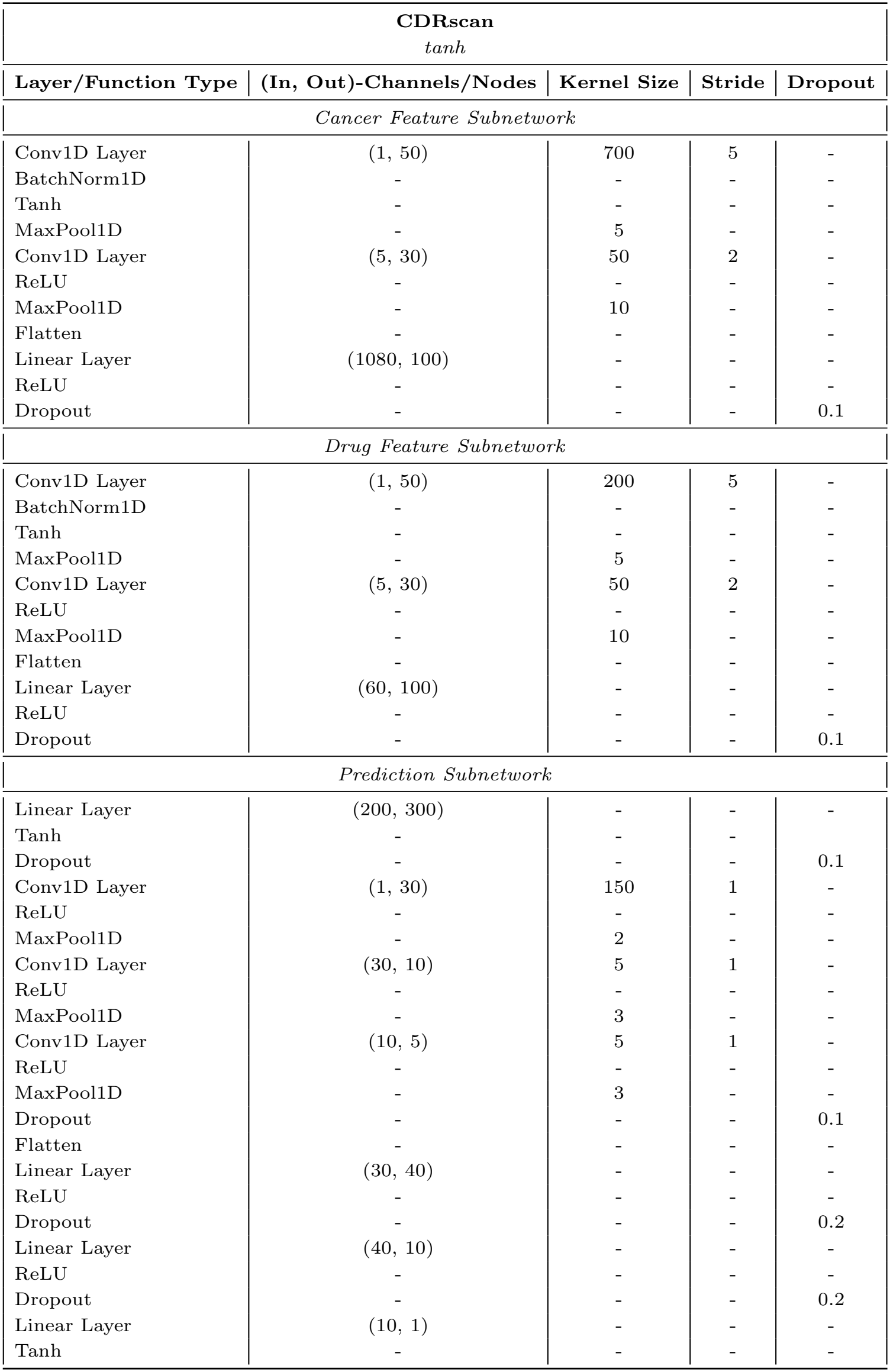
Hyperparameters of the one of the five submodels of CDRscan: the *tanh* model.

**Table S10.**
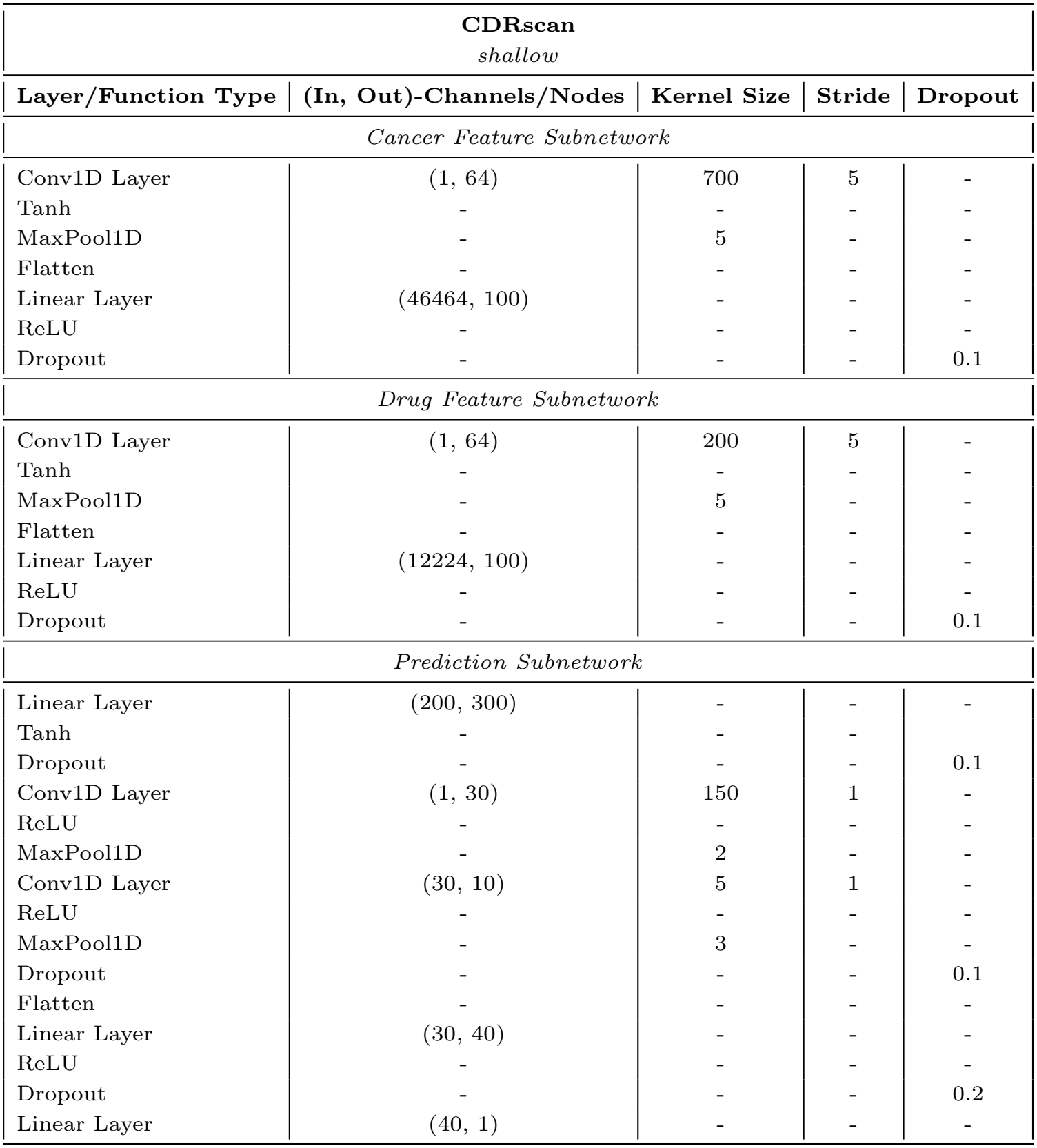
Hyperparameters of the one of the five submodels of CDRscan: the *shallow* model.

**Table S11.** Hyperparameters of the one of the five submodels of CDRscan: the *unified* model.

| **CDRscan** |  |  |  |  |
| *unified* |  |  |  |  |
| **Layer/Function Type** | **(In, Out)-Channels/Nodes** | **Kernel Size** | **Stride** | **Dropout** |
|---|---|---|---|---|
| *Unified Input Feature Subnetwork* |  |  |  |  |
| Conv1D Layer | (1, 50) | 700 | 5 | - |
| Tanh | - | - | - | - |
| MaxPool1D | - | 5 | - | - |
| Conv1D Layer | (5, 30) | 50 | 2 | - |
| ReLU | - | - | - | - |
| MaxPool1D | - | 10 | - | - |
| Flatten | - | - | - | - |
| Linear Layer | (1260, 100) | - | - | - |
| ReLU | - | - | - | - |
| Dropout | - | - | - | 0.1 |
| *Prediction Subnetwork* |  |  |  |  |
| Linear Layer | (100, 300) | - | - | - |
| Tanh | - | - | - |  |
| Dropout | - | - | - | 0.1 |
| Conv1D Layer | (1, 30) | 150 | 1 | - |
| ReLU | - | - | - | - |
| MaxPool1D | - | 2 | - | - |
| Conv1D Layer | (30, 10) | 5 | 1 | - |
| ReLU | - | - | - | - |
| MaxPool1D | - | 3 | - | - |
| Conv1D Layer | (10, 5) | 5 | 1 | - |
| ReLU | - | - | - | - |
| MaxPool1D | - | 3 | - | - |
| Dropout | - | - | - | 0.1 |
| Flatten | - | - | - | - |
| Dropout | - | - | - | 0.2 |
| Linear Layer | (30, 1) | - | - | - |

##### DeepCDR (both, multi-drug, single-task)

Deep Cancer Drug Response (DeepCDR), published in 2020 by Liu et al. (48), utilizes three omics subnetworks (mutation, methylation, and gene expression), each generating a latent representation of CLs, which are concatenated with the latent representation of a molecular graph generated by a graph convolution subnetwork. The concatenated latent representation of the three cell features and the pooled molecular graph is then passed to a convolutional prediction head that computes the IC_50_. Our implementation of DeepCDR is based on the published article by Liu et al. (48) and the referenced GitHub repository (https://github.com/kimmo1019/DeepCDR). For model training, Liu et al. employed CCLE (5) multi-omics data exclusively, whereas we used GDSC data exclusively. We filtered the gene expression values according to their approach, which selected expression values based on 697 genes from the CGC. Of the 697 genes, 34 were missing in the GDSC data, namely *KMT2C, PABPC1, HIF1A, SRSF3, MYCL, KMT2A, FKBP9, CDKN1A, SPECC1, HOXD11, BTG1, APC, NKX2-1, BRCA2, ACKR3, RSPO3, RGPD3, FLCN, BUB1B, GMPS, KMT2D, SDHAF2, FEN1, SOX2, NUTM1, NUTM2A, NUTM2B, MDS2, SDHD, DCTN1, MTCP1, SSX2, CEBPA, C15orf65*, such that consequently only 663 genes were used in our implementation of DeepCDR, changing layer sizes in comparison to Liu et al.’s version. The hyperparameters for all submodels of DeepCDR are listed in Table S12 - S17, including the general hyperparameters for model training. We trained and evaluated DeepCDR in all experimental settings (random, cell-blind, drug-blind) in both classification and regression as it is a multi-drug, single-task approach that was proposed for both, regression and classification.

**Table S12.**
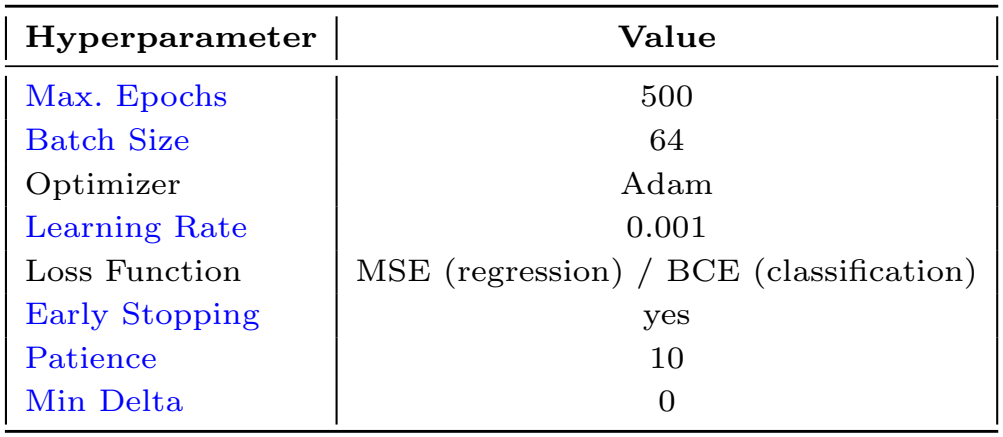
Overview of the general hyperparameters found or selected for DeepCDR.

| **Hyperparameter** | **Value** |
|---|---|
| Max. Epochs | 500 |
| Batch Size | 64 |
| Optimizer | Adam |
| Learning Rate | 0.001 |
| Loss Function | MSE (regression) / BCE (classification) |
| Early Stopping | yes |
| Patience | 10 |
| Min Delta | 0 |

**Table S13.**
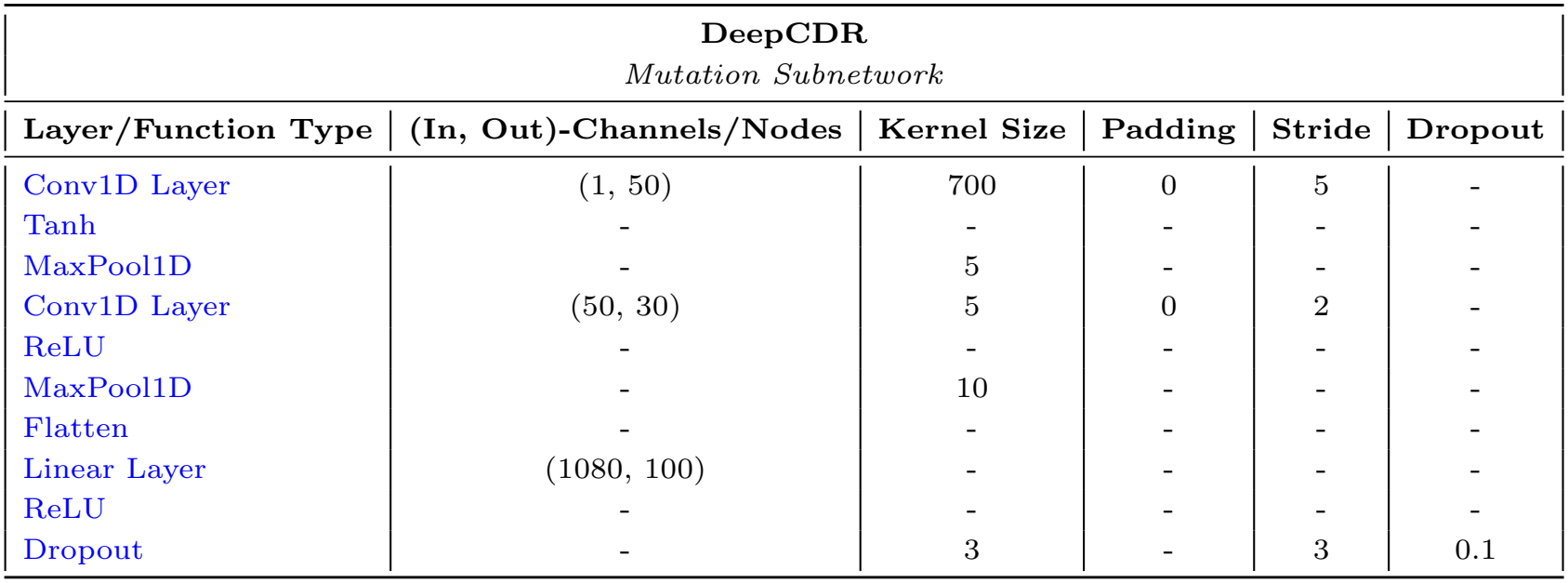
Overview of the mutation subnetwork of DeepCDR.

| **DeepCDR** |  |  |  |  |  |
| *Mutation Subnetwork* |  |  |  |  |  |
| **Layer/Function Type** | **(In, Out)-Channels/Nodes** | **Kernel Size** | **Padding** | **Stride** | **Dropout** |
|---|---|---|---|---|---|
| Conv1D Layer | (1, 50) | 700 | 0 | 5 | - |
| Tanh | - | - | - | - | - |
| MaxPool1D | - | 5 | - | - | - |
| Conv1D Layer | (50, 30) | 5 | 0 | 2 | - |
| ReLU | - | - | - | - | - |
| MaxPool1D | - | 10 | - | - | - |
| Flatten | - | - | - | - | - |
| Linear Layer | (1080, 100) | - | - | - | - |
| ReLU | - | - | - | - | - |
| Dropout | - | 3 | - | 3 | 0.1 |

**Table S14.** Overview of the gene expression subnetwork of DeepCDR.

| **DeepCDR** |  |  |  |
| *Gene Expression Subnetwork* |  |  |  |
| **Layer/Function Type** | **(In, Out)-Nodes** | **# of Features** | **Dropout** |
|---|---|---|---|
| Linear Layer | (663, 256) | - | - |
| Tanh | - | - | - |
| BatchNorm1D | - | 256 | - |
| Dropout | - | - | 0.1 |
| Linear Layer | (256, 100) | - | - |
| ReLU | - | - | - |

**Table S15.** Overview of the methylation subnetwork of DeepCDR.

| **DeepCDR** |  |  |  |
| *Methylation Subnetwork* |  |  |  |
| **Layer/Function Type** | **(In, Out)-Nodes** | **# of Features** | **Dropout** |
|---|---|---|---|
| Linear Layer | (14726, 256) | - | - |
| Tanh | - | - | - |
| BatchNorm1D | - | 256 | - |
| Dropout | - | - | 0.1 |
| Linear Layer | (256, 100) | - | - |
| ReLU | - | - | - |

**Table S16.** Overview of the drug subnetwork of DeepCDR.

| **DeepCDR** |  |  |  |
| *Drug Subnetwork* |  |  |  |
| **Layer/Function Type** | **(In, Out)-Channels** | **# of Features** | **Dropout** |
|---|---|---|---|
| GCNConv Layer | (75, 256) | - | - |
| ReLU | - | - | - |
| BatchNorm1D | - | 256 | - |
| Dropout | - | - | 0.1 |
| GCNConv Layer | (256, 256) | - | - |
| ReLU | - | - | - |
| BatchNorm1D | - | 256 | - |
| Dropout | - | - | 0.1 |
| GCNConv Layer | (256, 256) | - | - |
| ReLU | - | - | - |
| BatchNorm1D | - | 256 | - |
| Dropout | - | - | 0.1 |
| GCNConv Layer | (256, 256) | - | - |
| ReLU | - | - | - |
| BatchNorm1D | - | 256 | - |
| Dropout | - | - | 0.1 |
| GCNConv Layer | (256, 100) | - | - |
| ReLU | - | - | - |
| BatchNorm1D | - | 100 | - |
| MaxPool1D | - | 3 | - |

**Table S17.**
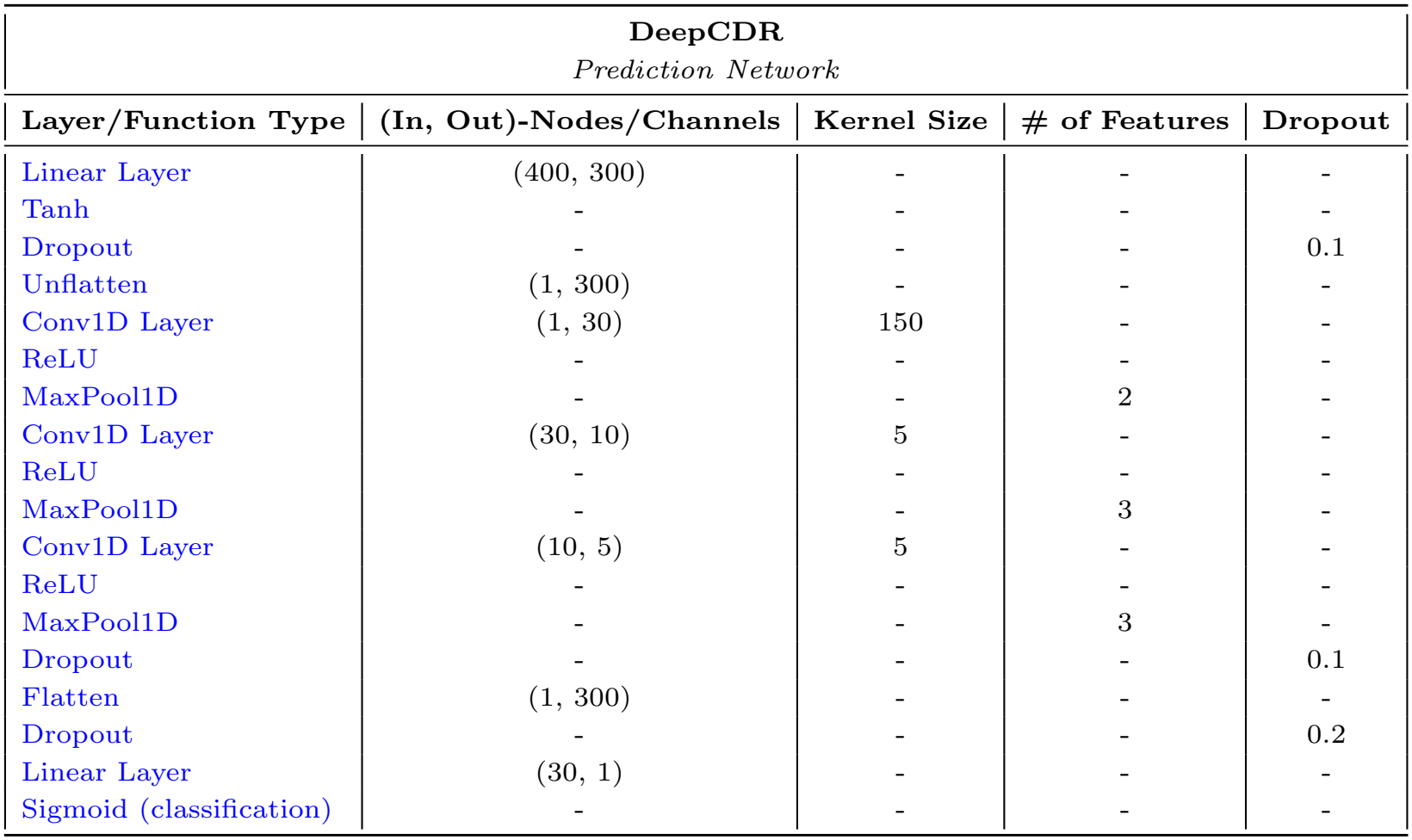
Overview of the prediction network of DeepCDR.

##### DeepDR (regression, multi-drug, multi-task)

Chiu et al. published the DeepDR model in 2019 (13). The distinctive feature of DeepDR is the simultaneous prediction for every drug in the dataset for a given CL, making it the only multi-task deep learning model considered here. The architecture consists of one autoencoder for gene expression and one for mutation data. After pretraining, the autoencoders are used to generate two latent representations of the input features for a CL, which serve as input for a prediction head that computes the IC_50_ for each drug in the dataset simultaneously. Our re-implementation of DeepDR was based on the descriptions in Chiu et al.’s article (13) and the linked GitHub repository (https://github.com/chenlabgccri/DeepDR). The gene expression and mutation autoencoders in the original work were pretrained on The Cancer Genome Atlas (TCGA) (29), and final model training of the encoders and prediction network was performed on CCLE data. As we solely used GDSC data, both pretraining and training were done with GDSC data, and therefore, in our implementation, autoencoder input and output sizes differ from the ones in Chiu et al.’s work. The learning rate was not found in the paper, and in their GitHub repository, they used the default learning rate of the TensorFlow Adam optimizer. Since they specified the TensorFlow version 1.4^4^, we could conclude that their learning rate was 0.001. Thus, we selected this value for our implementation of DeepDR. General hyperparameters can be found in Table S18, followed by tables with specific information on the nodes and layers of the autoencoders. We trained and evaluated DeepDR only in the regression, cell-blind setting, for two reasons: First, the model was originally proposed for regression only. Second, its architecture encodes each drug as a separate output node, which collapses the dataset matrix into a list of cell lines. This design makes drug-blind evaluation impossible. Moreover, similar as for the single drug models, it also means that even a random split would implicitly reduce to a cell-blind split, since cell lines are the only entity left to split on.

**Table S18.** Overview of the general hyperparameters found or selected for the autoencoders of DeepDR.

| **Hyperparameter** | **Value** |
|---|---|
| Max. Epochs | 100 |
| Batch Size | 64 |
| Loss Function | MSE |
| Optimizer | Adam |
| Learning Rate | 0.001 |
| Early Stopping | no |
| Weight Initialization | He-uniform distribution |

**Table S19.** Hyperparameters found or selected for the autoencoders of DeepDR. For the gene expression autoencoder *n* = 17419 and for the mutation autoencoder *n* = 18847

| **DeepDR** |  |
| *Gene Expression / Mutation Autoencoder* |  |
| **Layer/Function Type** | **(In, Out)-Nodes** |
|---|---|
| Linear Layer | (*n*, 1024) |
| ReLU | - |
| Linear Layer | (1024, 256) |
| ReLU | - |
| Linear Layer | (256, 64) |
| Linear Layer | (64, 256) |
| ReLU | - |
| Linear Layer | (256, 1024) |
| ReLU | - |
| Linear Layer | (1024, *n*) |

**Table S20.**
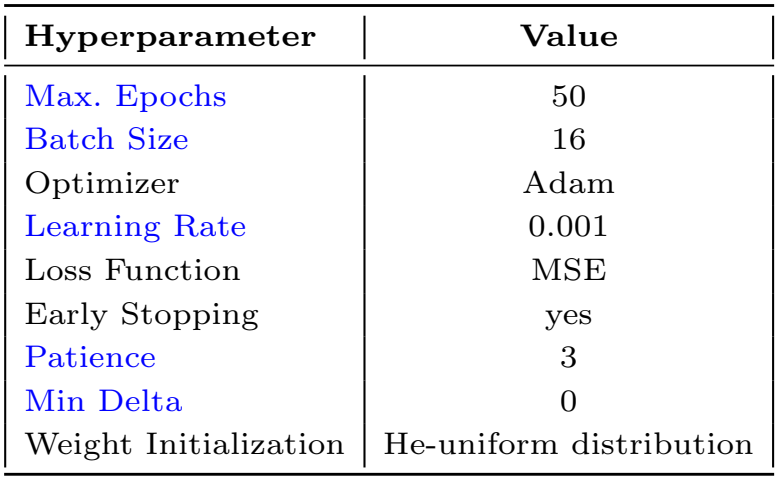
Overview of the general hyperparameters found or selected for the full DeepDR model.

**Table S21.** Overview of the hyperparameters of the prediction feed forward network of the DeepDR model.

| **DeepDR** |  |
| *Prediction Feed Forward* |  |
| **Layer/Function Type** | **(In, Out)-Nodes** |
|---|---|
| Linear Layer | (128, 128) |
| ReLU | - |
| Linear Layer | (128, 128) |
| ReLU | - |
| Linear Layer | (128, 128) |
| ReLU | - |
| Linear Layer | (128, 128) |
| ReLU | - |
| Linear Layer | (128, 1) |

##### DeepDSC (regression, multi-drug, single-task)

DeepDSC by Li et al. (44), published in 2019, employs an autoencoder to reduce the dimensionality of the CL gene expression input features. The pretrained encoder generates a lower-dimensional latent representation, which is then concatenated with Morgan fingerprints as drug features, and this vector is passed through linear layers to predict the IC_50_ for the given CL and drug input. Li et al. did not provide any public code on a GitHub repository or similar, which is why our implementation is solely based on their article (44). In the original work, the Morgan fingerprints (256-bit, radius=2) were generated by an R package called camb. While the GitHub repository of camb is still available, due to long inactivity and version incompatibilities we decided to use RDKit instead. The fingerprints are then concatenated with the latent representation generated by the gene expression encoder and fed into the prediction head. The hyperparameters of the autoencoder can be found in Table S22, with information on the layers and nodes in Table S23. For hyperparameters of the prediction head, consult Table S24 and S25. We trained and evaluated DeepDSC in all regression experimental settings (random, cell-blind, drug-blind) as it is a multi-drug, single-task approach but was not proposed for classification in the original publication.

**Table S22.** Overview of the general hyperparameters found or selected for the gene expression autoencoder of DeepDSC.

| **Hyperparameter** | **Value** |
|---|---|
| Max. Epochs | 200 |
| Batch Size | 64 |
| Optimizer | Adamax |
| Learning Rate | 0.0001 |
| Loss Function | Cross Entropy |
| Early Stopping | yes |
| Patience | 10 |
| Min Delta | 0 |
| Weight Initialization | Xavier-uniform distribution |
| Gradient Clipping | 1.0 |

**Table S23.** Overview of the specific layers found or selected for the gene expression autoencoder of DeepDSC.

| **DeepDSC** |  |
| *Gene Expression Autoencoder* |  |
| **Layer/Function Type** | **(In, Out)-Nodes** |
|---|---|
| Linear Layer | (17419, 2000) |
| SELU | - |
| Linear Layer | (2000, 1000) |
| SELU | - |
| Linear Layer | (1000, 500) |
| Linear Layer | (500, 1000) |
| SELU | - |
| Linear Layer | (1000, 2000) |
| SELU | - |
| Linear Layer | (2000, 17419) |
| Sigmoid | - |

**Table S24.** Overview of the general hyperparameters found or selected for DeepDSC.

| **Hyperparameter** | **Value** |
|---|---|
| Max. Epochs | 200 |
| Batch Size | 64 |
| Optimizer | Adamax |
| Learning Rate | 0.0004 |
| Loss Function | RMSE |
| Early Stopping | yes |
| Patience | 30 |
| Min Delta | 0 |
| Weight Initialization | He-normal distribution |
| Gradient Clipping | 5.0 |

**Table S25.** Overview of the specific layers found or selected for the prediction head of DeepDSC.

| **DeepDSC** |  |
| *Prediction Feed Forward* |  |
| **Layer/Function Type** | **(In, Out)-Nodes** |
|---|---|
| Linear Layer | (756, 1000) |
| ELU | - |
| Linear Layer | (1000, 800) |
| ELU | - |
| Linear Layer | (500, 100) |
| ELU | - |
| Linear Layer | (100, 1) |

##### DVFGCDR (regression, multi-drug, single-task)

The Dual-View Fusion Graph neural network for Cancer Drug Response prediction (DVFGCDR), published in late 2025 by Huang et al. (28), is one of the most recent architectures in DSP, and our implementation of this approach is based on the publication and the available code on GitHub (https://github.com/1075793472/DVFGCDR). It combines two drug graph convolutional neural networks to encode both 2D and 3D molecular information, and for CL features, it employs gene expression values that are reduced in dimensionality through principal component analysis (PCA) and a linear neural network encoder that generates latent feature vectors. The aggregated drug feature vectors are then concatenated with the gene expression latent vector and passed through a prediction head for the final output. We utilized their code directly to generate the PyTorch Geometric Data objects for the 2D and 3D molecular representation for the drugs in our dataset. The hyperparameters for all submodels such as the learning rate and optimizer are listed in Table S26, and for information on layers and hyperparameters of each subnetwork, please consult Table S27 - S31. In the original publication, the PCA space was set to the amount of cell lines. As the amount of CLs in the training set changes between the cell-blind and the other experiments, we always choose the maximum amount of CLs in the training data as the dimensionality of the PCA space. Consequently, the input layer dimensions of the gene expression subnetwork is identical to the PCA space and, thus, changes between cell-blind and the other experiments. Additionally, apart from the loss function in classification, we were unable to find further information or code on how the model was adapted for classification. Therefore, we choose the common approach to just add a sigmoid layer after the last linear layer of the prediction head and selected the binary cross entropy loss as described in the paper. We trained and evaluated DVFGCDR in all experimental settings (random, cell-blind, drug-blind) in both classification and regression as it is a multi-drug, single-task approach that was proposed for both regression and classification.

**Table S26.** Overview of the general hyperparameters found or selected for DVFGCDR.

| **Hyperparameter** | **Value** |
|---|---|
| Max. Epochs | 300 |
| Batch Size | 128 |
| Optimizer | Adam |
| Learning Rate | 0.00001 |
| Loss Function | MSE (regression) / BCE (classification) |
| Early Stopping | yes |
| Patience | 0 |
| Min Delta | 0 |

**Table S27.**
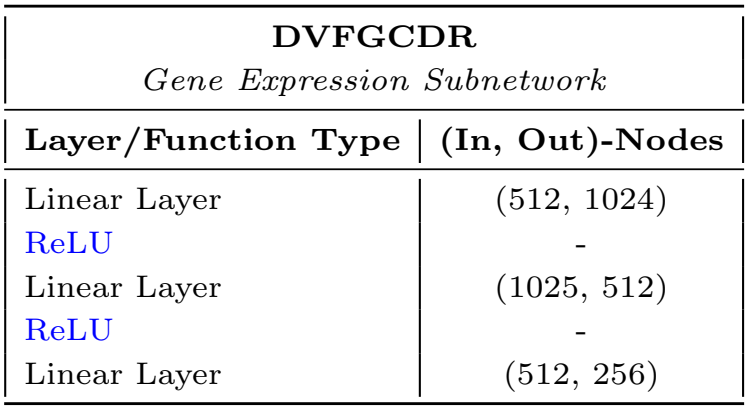
Overview of the specific layers found for the gene expression subnetwork of the DVFGCDR model.

| **DVFGCDR** |  |
| *Gene Expression Subnetwork* |  |
| **Layer/Function Type** | **(In, Out)-Nodes** |
|---|---|
| Linear Layer | (512, 1024) |
| ReLU | - |
| Linear Layer | (1025, 512) |
| ReLU | - |
| Linear Layer | (512, 256) |

**Table S28.** Overview of the DVFGConv_2D drug subnetwork for the 2D molecular graph.

| **DVFGCDR** |  |  |
| *DVFGConv_2D Drug Subnetwork* |  |  |
| **Layer/Function Type** | **(In, Out)-Channels** | **# of Features** |
|---|---|---|
| Embedding | (16, 32) | - |
| Embedding | (6, 32) | - |
| Embedding | (6, 32) | - |
| Embedding | (6, 32) | - |
| Sum | - | - |
| Concat | (32+32+1) = 65 | - |
| Embedding | (6, 15) | - |
| Concat | (15+1) = 16 | - |
| GINEConv Layer | (65, 32) | - |
| Linear Layer | (81, 81) | - |
| ReLU | - | - |
| Linear Layer | (81, 32) | - |
| ReLU | - | - |
| BatchNorm1D | - | 32 |
| GINEConv Layer | (32, 32) | - |
| Linear Layer | (48, 128) | - |
| ReLU | - | - |
| Linear Layer | (128, 32) | - |
| ReLU | - | - |
| BatchNorm1D | - | 32 |
| GINEConv Layer | (32, 32) | - |
| Linear Layer | (48, 128) | - |
| ReLU | - | - |
| Linear Layer | (128, 32) | - |
| ReLU | - | - |
| BatchNorm1D | - | 32 |
| GINEConv Layer | (32, 48) | - |
| Linear Layer | (48, 32) | - |
| ReLU | - | - |
| Linear Layer | (32, 48) | - |
| ReLU | - | - |
| BatchNorm1D | - | 48 |

**Table S29.** Overview of the DVFGConv_3D drug subnetwork for the 3D molecular graph.

| **DVFGCDR** |  |  |
| *DVFGConv_3D Drug Subnetwork* |  |  |
| **Layer/Function Type** | **(In, Out)-Channels** | **# of Features** |
|---|---|---|
| EdgeConv Layer | (3, 64) | - |
| Linear Layer | (6, 64) | - |
| ReLU | - | - |
| Linear Layer | (64, 64) | - |
| ReLU | - | - |
| BatchNorm1D | - | 64 |
| EdgeConv Layer | (64, 256) | - |
| Linear Layer | (128, 256) | - |
| ReLU | - | - |
| Linear Layer | (256, 256) | - |
| ReLU | - | - |
| BatchNorm1D | - | 256 |
| EdgeConv Layer | (256, 256) | - |
| Linear Layer | (512, 256) | - |
| ReLU | - | - |
| Linear Layer | (256, 256) | - |
| ReLU | - | - |
| BatchNorm1D | - | 256 |
| EdgeConv Layer | (256, 208) | - |
| Linear Layer | (512, 208) | - |
| ReLU | - | - |
| Linear Layer | (208, 208) | - |
| ReLU | - | - |
| BatchNorm1D | - | 208 |

**Table S30.**
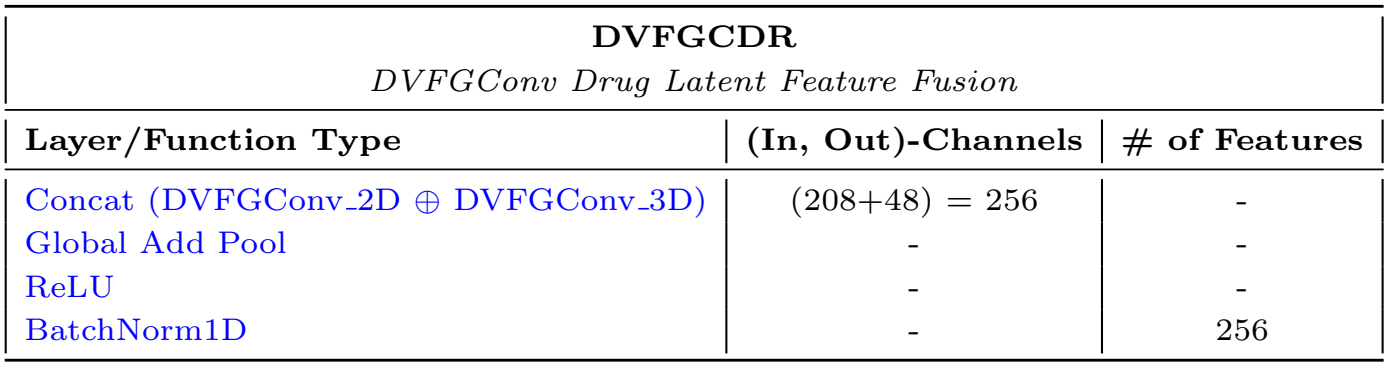
Overview of the fusion of the DVFGConv_2D and DVFGConv_3D subnetwork outputs.

| **DVFGCDR**<br>*DVFGConv Drug Latent Feature Fusion* |  |  |
| **Layer/Function Type** | **(In, Out)-Channels** | **# of Features** |
|---|---|---|
| Concat (DVFGConv_2D ⊕ DVFGConv_3D) | (208+48) = 256 | - |
| Global Add Pool | - | - |
| ReLU | - | - |
| BatchNorm1D | - | 256 |

**Table S31.** Overview of the specific layers found for the prediction head of the DVFGCDR model.

| **DVFGCDR** |  |  |
| *Prediction Feed Forward* |  |  |
| **Layer/Function Type** | **(In, Out)-Nodes** | **Dropout** |
|---|---|---|
| Linear Layer | (512, 1024) | - |
| Drouput | - | 0.2 |
| ReLU | - | - |
| Linear Layer | (1025, 512) | - |
| Drouput | - | 0.2 |
| ReLU | - | - |
| Linear Layer | (512, 256) | - |
| Drouput | - | 0.2 |
| ReLU | - | - |
| Linear Layer | (256, 1) | - |
| Sigmoid (classification) | - | - |

##### MOLI (classification, single-drug, single-task)

Published in 2019, the Multi-Omics Late Integration (MOLI) model by Sharifi-Noghabi et al. (67) uses three different omics types, namely mutations, gene expression, and copy number alterations, and as a single-drug model, utilizes no drug features. It uses simple linear layers to compute smaller latent representations of each omics input, which are concatenated and passed through a linear layer and sigmoid function to generate binary class labels. Our implementation of MOLI was based on the article (67) and the referenced GitHub repository (https://github.com/hosseinshn/MOLI). In the original article, MOLI was trained on data from the GDSC, the TCGA, and the Patient Derived Xenografts (PDX) dataset (24). In our implementation, the cell line input features for gene expression, copy number alterations, and mutation-status values from the GDSC were used exclusively, such that the input sizes of each encoder subnetwork differ and match the length of an omics sample. As MOLI is a single-drug model, it is trained separately for each drug and requires hyperparameter tuning for each. In the source material, eight drugs were investigated, of which six were also included in our dataset. For these drugs, we used the hyperparameters reported in the Supplement of (67). For all other drugs in our dataset, we used the averaged hyperparameters of these reported drug models, rounded to commonly used values (e.g., an average learning rate of 0.11032 was rounded to 0.1). The specific values can be seen in Table S32 and Table S33. Lastly, from the supplementary material and GitHub repository by Sharifi-Noghabi et al., it is apparent that dropout is performed on the output of the prediction network. We decided to remove this, as we believe it to be a mistake, since with the average dropout rate of 0.5, half of the training samples would be arbitrarily predicted as zero. We trained and evaluated MOLI only in the classification cell-blind experimental setting as it is a single-drug model (see explanation in subsection 2.3) that was not proposed for regression in the original publication.

**Table S32.** Overview of the general hyperparameters found or selected for the prediction network of the MOLI model.

| **Hyperparameter** | **Value** |
|---|---|
| Max. Epochs | 200 |
| Batch Size | 32 |
| Optimizer | Adagrad |
| Learning Rate Prediction Feed Forward | 0.1 |
| Learning Rate Gene Expression Encoder | 0.1 |
| Learning Rate Mutation Encoder | 0.2 |
| Learning Rate CNV Encoder | 0.1 |
| Loss Function | Binary Cross Entropy |
| Early Stopping | yes |
| Patience | 10 |
| Min Delta | 0 |
| Margin | 0.9 |
| Gamma | 0.5 |

**Table S33.** Overview of the hyperparameters of the subnetworks of the MOLI model.

| **MOLI** |  |  |  |
| **Layer/Function Type** | **(In, Out)-Nodes** | **# of Features** | **Dropout** |
|---|---|---|---|
| *Mutation Encoder* |  |  |  |
| Linear Layer | (18847, 128) | - | - |
| BatchNorm1D | - | 128 | - |
| ReLU | - | - | - |
| Dropout | - | - | 0.5 |
| *Gene Expression Encoder* |  |  |  |
| Linear Layer | (17419, 256) | - | - |
| BatchNorm1D | - | 256 | - |
| ReLU | - | - | - |
| Dropout | - | - | 0.5 |
| *Copy Number Variations Encoder* |  |  |  |
| Linear Layer | (15225, 512) | - | - |
| BatchNorm1D | - | 512 | - |
| ReLU | - | - | - |
| Dropout | - | - | 0.5 |
| *Prediction Feed Forward* |  |  |  |
| Linear Layer | (896, 1) | - | - |
| Sigmoid | - | - | - |

##### tCNNS (regression, multi-drug, single-task)

Liu et al. published the twin Convolutional Neural Network (tCNNS) in 2019 (47). It employs two convolutional subnetworks to generate latent vectors, one for cancer features from the GDSC, which encode known cancer associated mutations and copy number alterations in a bit-vector, and a second one used on one-hot encoded SMILES strings as drug features. The representations from the subnetworks are then propagated through a feedforward prediction head that computes the IC_50_ output. We based our implementation of tCNNS on the published paper (47) and the connected GitHub repository (https://github.com/Lowpassfilter/tCNNS-Project). In Table S34, general hyperparameters such as the optimizer, loss function, and learning rate are reported. The hyperparameters for the cancer feature and drug convolutional subnetworks, as well as the prediction head are shown in Table S35 and S36. We trained and evaluated tCNNS in all regression experimental settings (random, cell-blind, drug-blind) as it is a multi-drug, single-task approach, but it was not proposed for classification in the original publication.

**Table S34.** Overview of the general hyperparameters found or selected for tCNNS.

| **Hyperparameter** | **Value** |
|---|---|
| Max. Epochs | 500 |
| Batch Size | 100 |
| Optimizer | Adam |
| Learning Rate | 0.0001 |
| Loss Function | MSE |
| Early Stopping | yes |
| Patience | 10 |
| Min Delta | 0 |

**Table S35.** Hyperparameters of the cancer features and drug subnetworks of the tCNNS model. For the drug feature subnetwork *n* = 1 and for the cancer feature subnetwork *n* = 173.

| **tCNNS** |  |  |  |  |
| *Convolutional Subnetworks* |  |  |  |  |
| **Layer/Function Type** | **(In, Out)-Channels** | **Kernel Size** | **Padding** | **Stride** |
|---|---|---|---|---|
| Conv1D Layer | (*n*, 40) | 7 | 3 | - |
| ReLU | - | - | - | - |
| MaxPool1D | - | 3 | - | 3 |
| Conv1D Layer | (40, 80) | 7 | 3 | - |
| ReLU | - | - | - | - |
| MaxPool1D | - | 3 | - | 3 |
| Conv1D Layer | (80, 60) | 7 | 3 | - |
| ReLU | - | - | - | - |
| MaxPool1D | - | 3 | - | 3 |

**Table S36.**
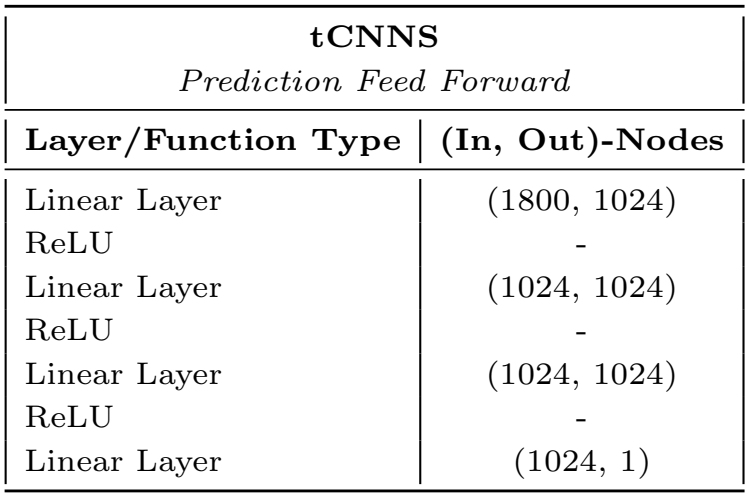
Hyperparameters of the prediction feed forward network of the tCNNS model.

| **tCNNS** |  |
| *Prediction Feed Forward* |  |
| **Layer/Function Type** | **(In, Out)-Nodes** |
|---|---|
| Linear Layer | (1800, 1024) |
| ReLU | - |
| Linear Layer | (1024, 1024) |
| ReLU | - |
| Linear Layer | (1024, 1024) |
| ReLU | - |
| Linear Layer | (1024, 1) |

#### Hyperparameter Tuning

In our benchmarking, we performed hyperparameter tuning for every split in the CV. We investigated the same hyperparameter spaces as reported in the original publications. For the following models we could not find which hyperparameters were tuned: CDRscan, DeepDSC, DeepCDR, DVFGCDR, tCNNS. For those, we only tuned learning rate and batch size as shown in Table S37.

**Table S37.**
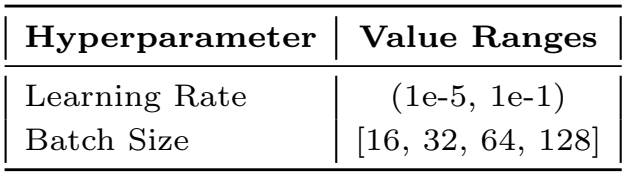
Investigated hyperparameter spaces of models for which we could not find tested hyperparameter combinations in the original publication.

For the DeepDR model, we found the hyperparameter combinations. listed in Table S38.

**Table S38.** Investigated hyperparameter space of the DeepDR Autoencoder as in the original publication.

| **Hyperparameter** | **Value Ranges** |
|---|---|
| Learning Rate | (1e-5, 1e-1) |
| Batch Size | [16, 32, 64, 128] |
| Hidden Layer 1 Dimension Encoder | [4096, 2048, 1024] |
| Hidden Layer 2 Dimension Encoder | [512, 256, 128] |
| Latent Layer Dimensions | [64, 32, 16] |

For the MOLI model, we found the hyperparameter combinations listed in Table S39.

**Table S39.** Investigated hyperparameter space of the MOLI model as in the original publication.

| **Hyperparameter** | **Value Ranges** |
|---|---|
| Learning Rate | (1e-5, 1e-1) |
| Batch Size | [8, 16, 32, 64] |
| Margin | [0.5, 1, 1.5, 2, 2.5, 3, 3.5] |
| Gamma | [0.1, 0.2, 0.3, 0.4, 0.5, 0.6] |
| Weight Decay | [0.0001, 0.001, 0.01, 0.1] |
| Dropout | [0.3, 0.4, 0.5, 0.6, 0.7, 0.8] |
| Dropout CNV Subnet | [0.3, 0.4, 0.5, 0.6, 0.7, 0.8] |
| Dropout EXP Subnet | [0.3, 0.4, 0.5, 0.6, 0.7, 0.8] |
| Dropout MUT Subnet | [0.3, 0.4, 0.5, 0.6, 0.7, 0.8] |
| Hidden Dimensions Prediction Head | [16, 32, 64, 128, 256, 512, 1024, 2048] |
| Hidden Dimensions CNV Subnet | [16, 32, 64, 128, 256, 512, 1024, 2048] |
| Hidden Dimensions EXP Subnet | [16, 32, 64, 128, 256, 512, 1024, 2048] |
| Hidden Dimensions MUT Subnet | [16, 32, 64, 128, 256, 512, 1024, 2048] |

For the MORGOTH baseline model, we found the hyperparameter combinations listed in Table S40.

**Table S40.**
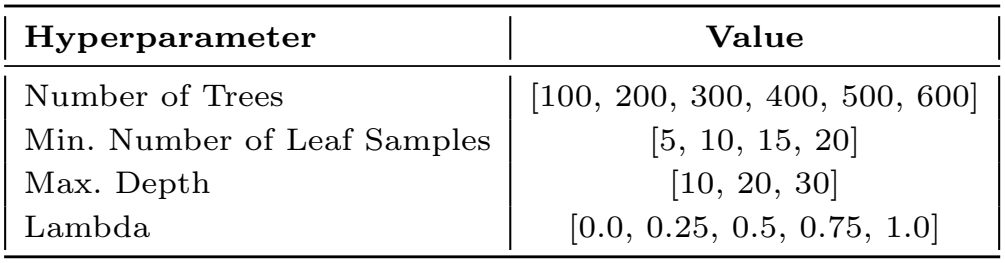
Investigated hyperparameter space of the MORGOTH baseline model as in the original publication.

##### Drug Representation Experiments

In the drug representation experiments, we selected SimpleNet and extended it to work with multiple drug representations as described in the Drug Representation Analysis section. To reduce the cost of hyperparameter tuning, we decreased the hyperparameter space as seen in Table S41 and number of trials to 10 based on our found optimal hyperparameters of SimpleNet in the previous experiments.

**Table S41.** Investigated hyperparameter space of the extended SimpleNet models in the drug representation experiments.

| **Hyperparameter** | **Value Ranges** |
|---|---|
| Learning Rate | (1e-6, 1e-3) |
| Batch Size | [32, 64, 128, 256] |

## Results

### Regression

**Table S42.** Overview of reported performances of published drug sensitivity models and baselines in other works. Specific results are only displayed if the model was benchmarked in at least two publications to allow for comparison or was the original architecture of the authors. In each column, the model developed in the respective publication is emphasized in bold font. All works were trained on ln(*IC*_50_) GDSC data (although versions varied), apart from Li et al. which used log_10_ values that here are transformed to natural log scale.

| RMSE Source | Ours | Liu (48) | Li (44) | Huang (28) | Liu (50) | Zhu (83) | Chen (11) |
|---|---|---|---|---|---|---|---|
| CDRscan | 1.257 ± 0.009 | 1.982 ± 0.005 |  | 1.982 ± 0.008 |  | 0.993 ± 0.013 |  |
| DeepCDR | 1.004 ± 0.007 | **1.058 ± 0.006** |  | 1.060 ± 0.004 | 1.189 ± 0.009 | 0.914 ± 0.019 | 1.173 |
| DeepDSC | 1.025 ± 0.005 |  | **1.197 ± 0.02** |  |  |  |  |
| DeepTTA |  |  |  | 0.952 ± 0.003 | 0.993 ± 0.008 |  |  |
| DVFGCDR | 0.949 ± 0.002 |  |  | **0.795 ± 0.004** |  |  |  |
| GraphDRP |  |  |  |  | 1.255 ± 0.013 | 0.953 ± 0.020 | 1.111 |
| MOLI |  | 2.282 ± 0.008 |  | 2.282 ± 0.008 | 2.282 ± 0.008 | 1.130 ± 0.027 |  |
| MTEGDRP |  |  |  |  | **0.948 ± 0.006** |  |  |
| tCNNS | 1.068 ± 0.002 | 1.782 ± 0.006 |  | 1.228 ± 0.003 | 1.324 ± 0.009 | 0.951 ± 0.009 | 1.615 |
| TGSA |  |  |  |  |  | **0.877 ± 0.008** |  |
| Neural Network | 1.014 ± 0.010 |  | 1.911 |  |  |  |  |
| Random forest |  | 2.27 | 1.727 ± 0.02 |  | 2.352 ± 0.005 |  |  |

**Fig. S1.**
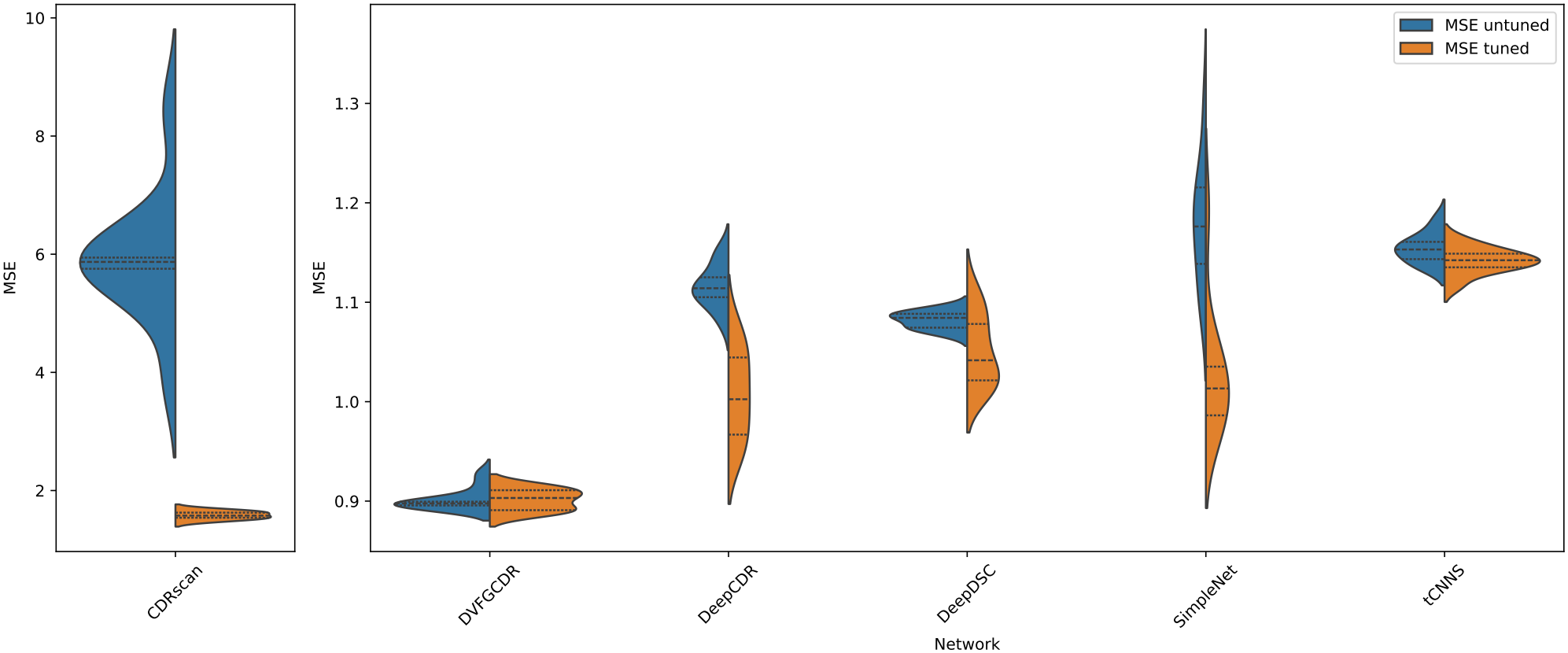
Violin plot of MSEs of models tuned and untuned in the regression random experiment.

**Fig. S2.**
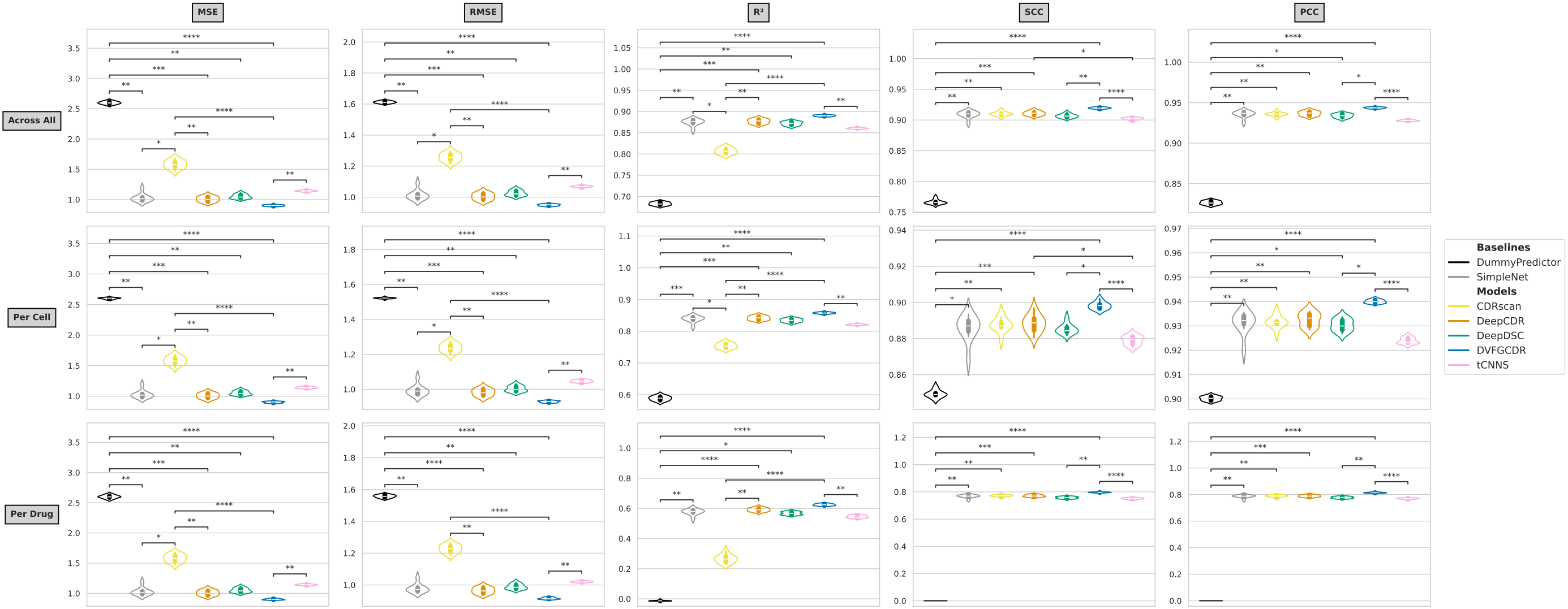
Violin plots of all measured performance metrics of the tested models in the regression random split. Each violin consists of the performance metric computed on each of the 10 test sets of the 2x5 repeated cross validation, which denotes the “Across All” row. In the “Per Cell” and “Per Drug” rows, the metrics are computed for each cell/drug in a split, which are then averaged over all cells/drugs of a split.

**Fig. S3.**
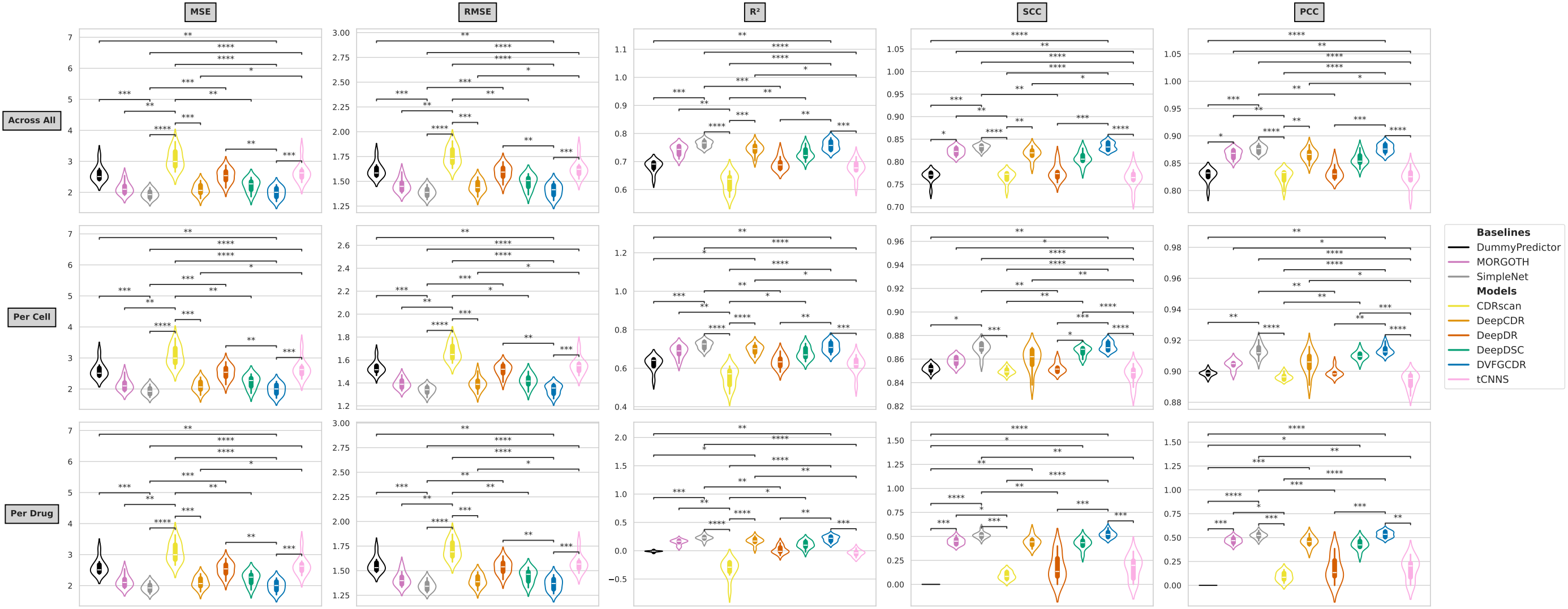
Violin plots of all measured performance metrics of the tested models in the regression cell-blind split. Each violin consists of the performance metric computed on each of the 10 test sets of the 2x5 repeated cross validation, which denotes the “Across All” row. In the “Per Cell” and “Per Drug” rows, the metrics are computed for each cell/drug in a split, which are then averaged over all cells/drugs of a split.

**Fig. S4.**
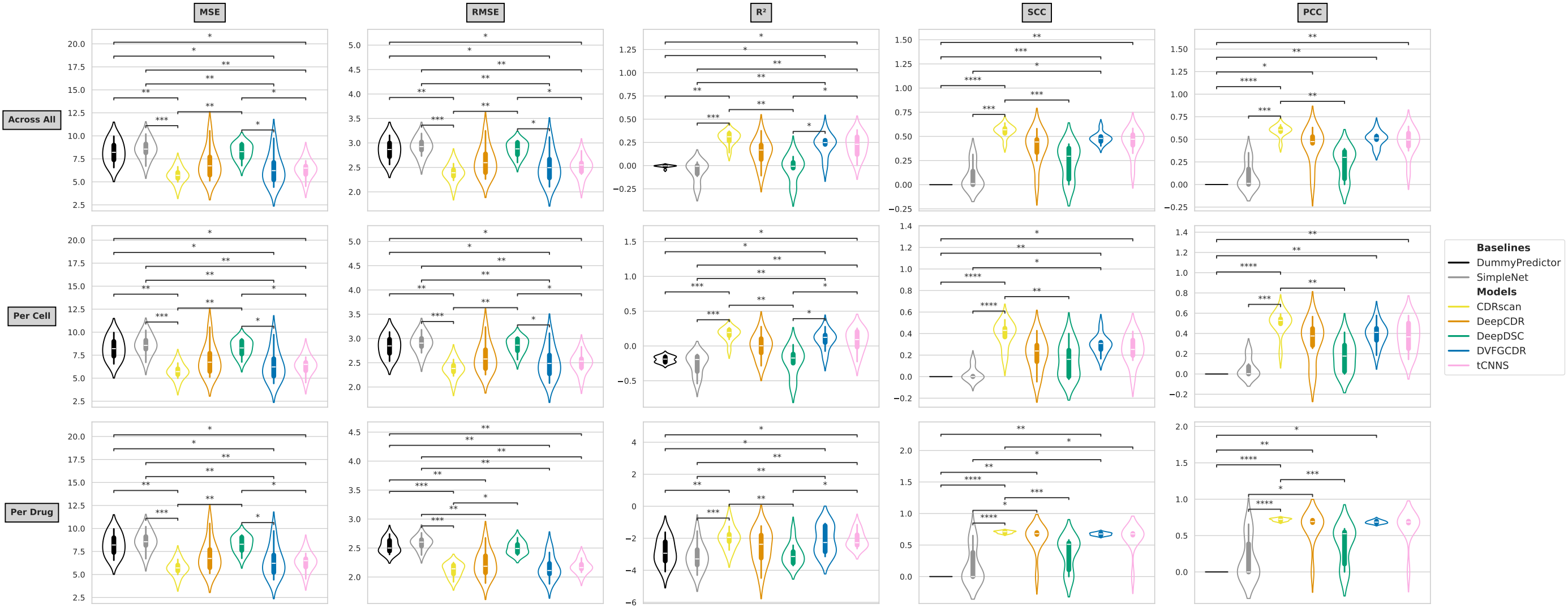
Violin plots of all measured performance metrics of the tested models in the regression drug-blind split. Each violin consists of the performance metric computed on each of the 10 test sets of the 2x5 repeated cross validation, which denotes the “Across All” row. In the “Per Cell” and “Per Drug” rows, the metrics are computed for each cell/drug in a split, which are then averaged over all cells/drugs of a split.

**Fig. S5.**
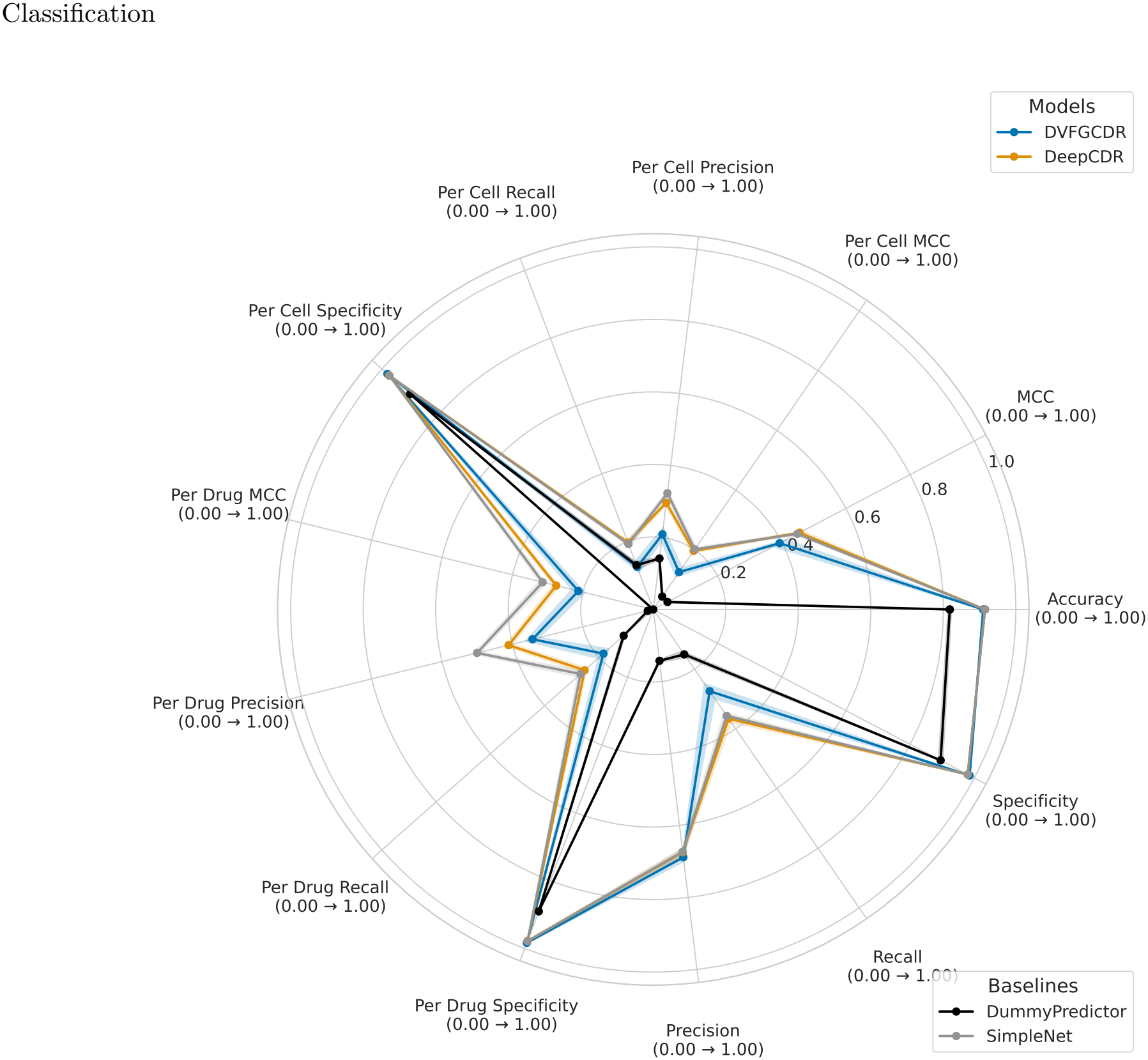
Radar chart of the random split classification experiment. Each axis corresponds to one performance metric, with the plotted value representing the mean across all 10 test sets of the 2×5 repeated cross validation; shaded regions indicate the standard error of the mean. Contrary to the regression experiments, all metrics naturally fall in range [0, 1] apart from the MCC, which, if necessary, was normalized to range [0, 1]. The displayed range for each axis is shown beneath its metric name. The “Per Cell” and “Per Drug” prefixes indicate that performance was first computed within each cell/drug and then averaged across all cells/drugs for a given split. (MCC – Matthews correlation coefficient)

**Fig. S6.**
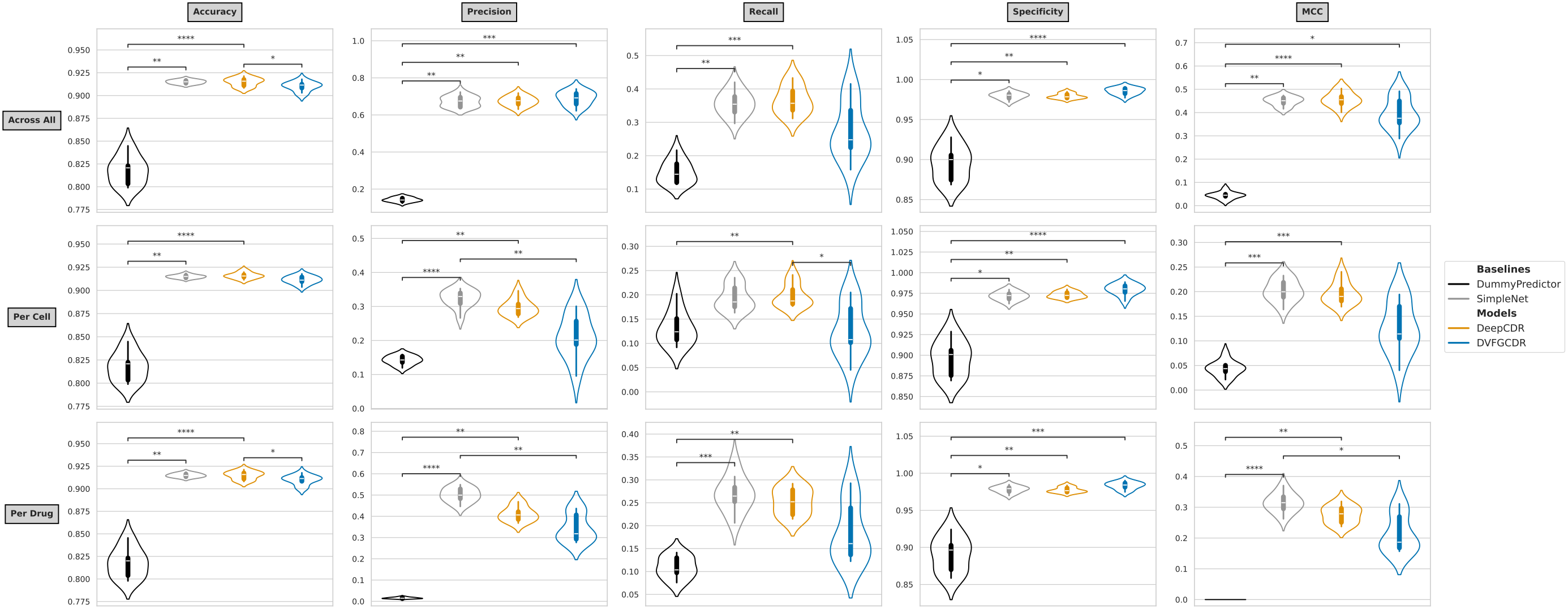
Violin plots of all measured performance metrics of the tested models in the classification random split. Each violin consists of the performance metric computed on each of the 10 test sets of the 2x5 repeated cross validation, which denotes the “Across All” row. In the “Per Cell” and “Per Drug” rows, the metrics are computed for each cell/drug in a split, which are then averaged over all cells/drugs of a split.

**Fig. S7.**
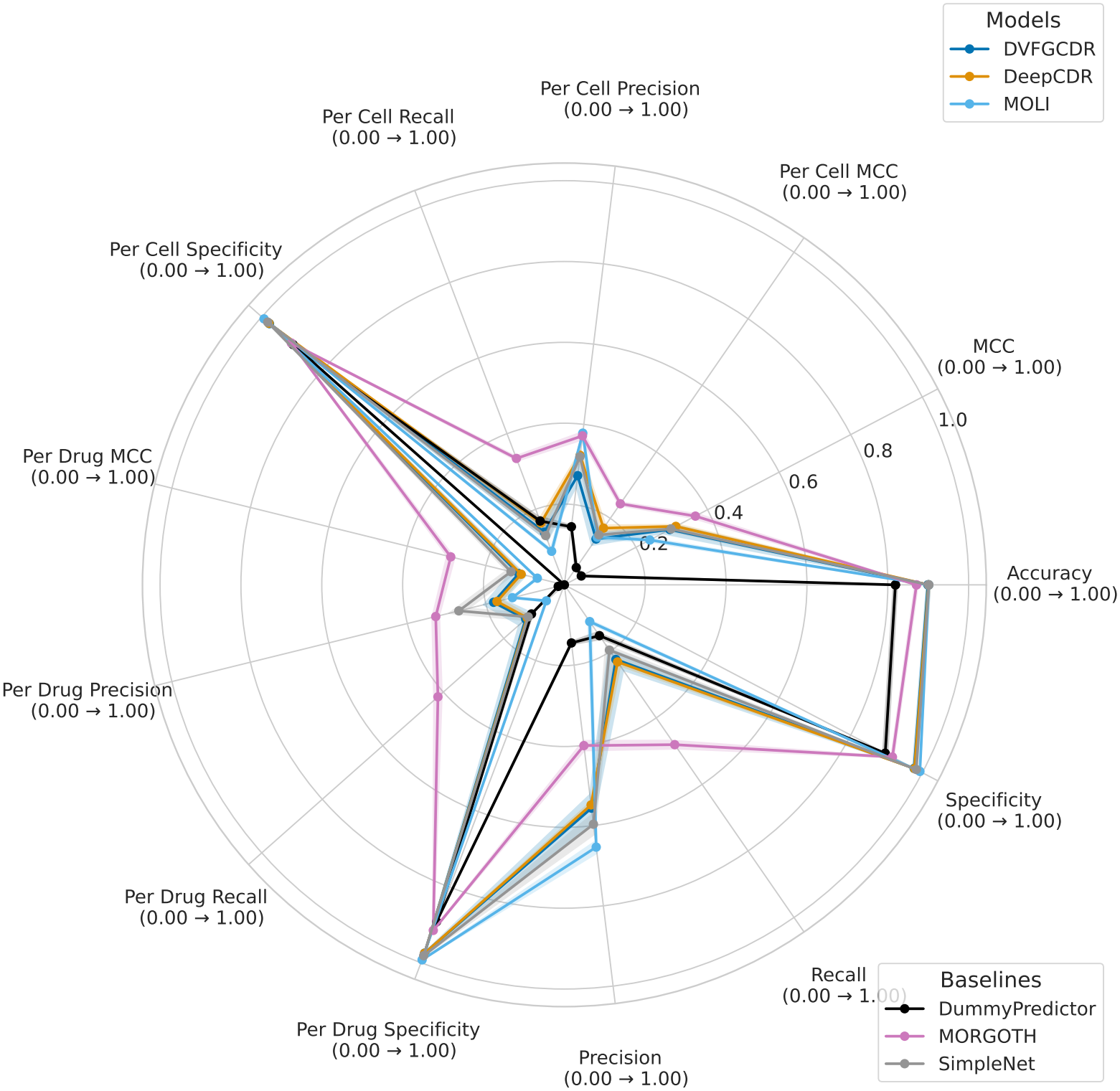
Radar chart of the cell-blind split classification experiment. Each axis corresponds to one performance metric, with the plotted value representing the mean across all 10 test sets of the 2×5 repeated cross validation; shaded regions indicate the standard error of the mean. Contrary to the regression experiments, all metrics naturally fall in range [0, 1] apart from the MCC, which, if necessary, was normalized to range [0, 1]. The displayed range for each axis is shown beneath its metric name. The “Per Cell” and “Per Drug” prefixes indicate that performance was first computed within each cell/drug and then averaged across all cells/drugs for a given split. (MCC – Matthews correlation coefficient)

**Fig. S8.**
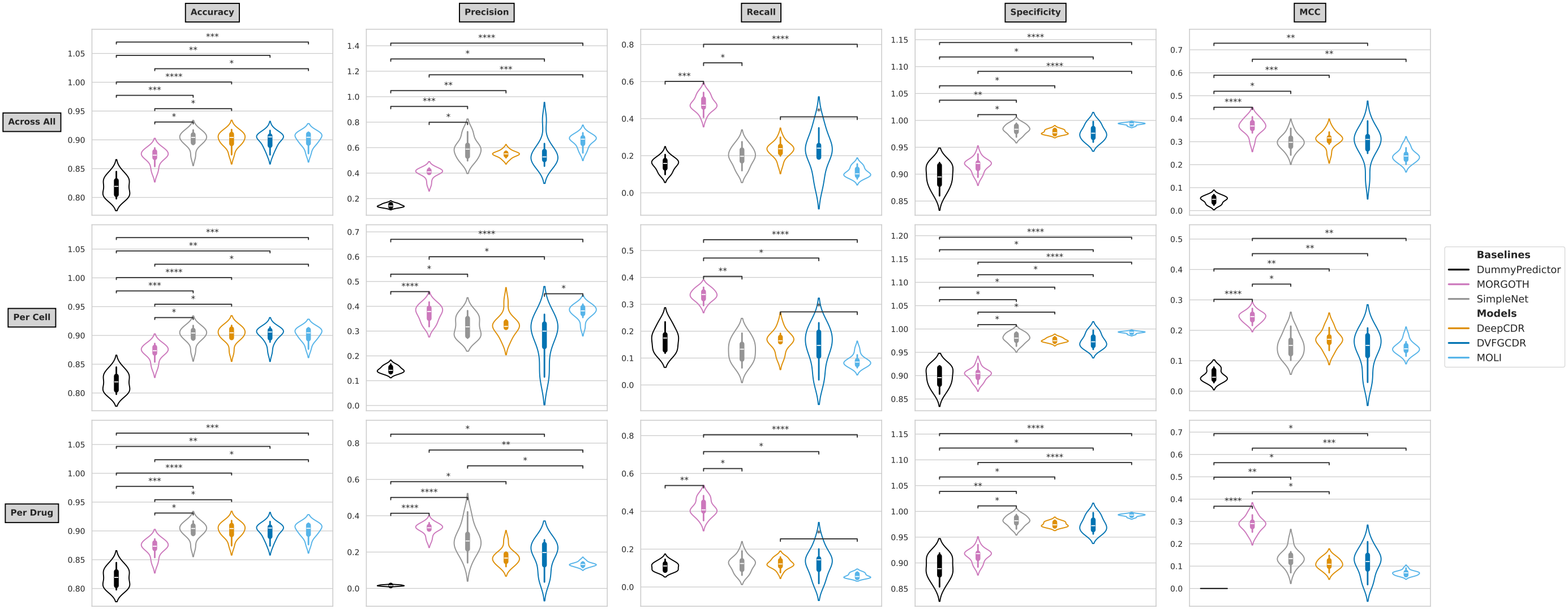
Violin plots of all measured performance metrics of the tested models in the classification cell-blind split. Each violin consists of the performance metric computed on each of the 10 test sets of the 2x5 repeated cross validation, which denotes the “Across All” row. In the “Per Cell” and “Per Drug” rows, the metrics are computed for each cell/drug in a split, which are then averaged over all cells/drugs of a split.

**Fig. S9.**
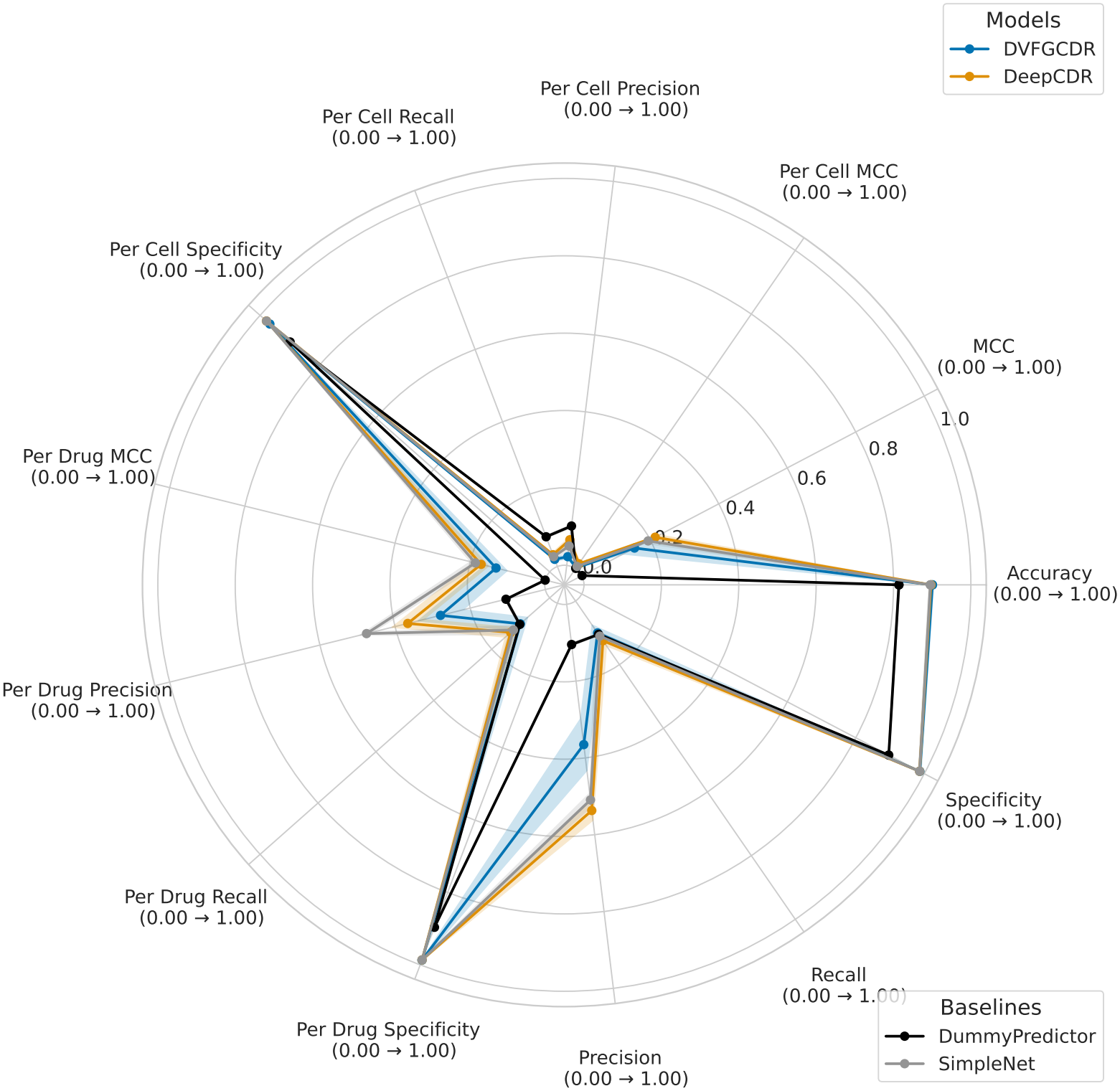
Radar chart of the drug-blind split classification experiment. Each axis corresponds to one evaluated performance metric, with the plotted value representing the mean across all 10 test sets of the 2×5 repeated cross validation; shaded regions indicate the standard error of the mean. Contrary to the regression experiments, all metrics naturally fall in range [0, 1] apart from the MCC, which, if necessary, was normalized to range [0, 1]. The displayed range for each axis is shown beneath its metric name. The “Per Cell” and “Per Drug” prefixes indicate that performance was first computed within each cell/drug and then averaged across all cells/drugs for a given split. (MCC – Matthews correlation coefficient)

**Fig. S10.**
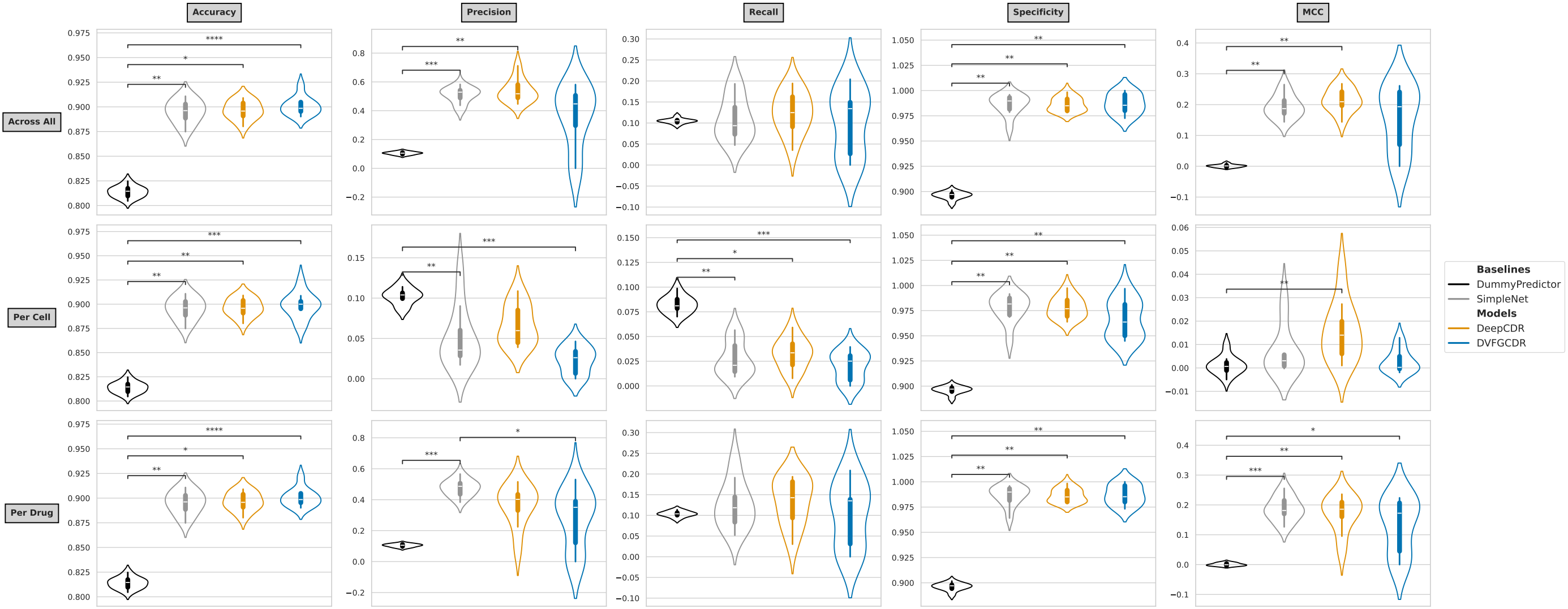
Violin plots of all measured performance metrics of the tested models in the classification drug-blind split. Each violin consists of the performance metric computed on each of the 10 test sets of the 2x5 repeated cross validation, which denotes the “Across All” row. In the “Per Cell” and “Per Drug” rows, the metrics are computed for each cell/drug in a split, which are then averaged over all cells/drugs of a split.

### Drug Representation Analysis

The fine-tuning of MoLFormer was only conducted for regression experiments, considering the very high runtime (over 14 days) and the fact that it showed no relevant performance increase in regression compared to the zero-shot MoLFormer embeddings.

**Fig. S11.**
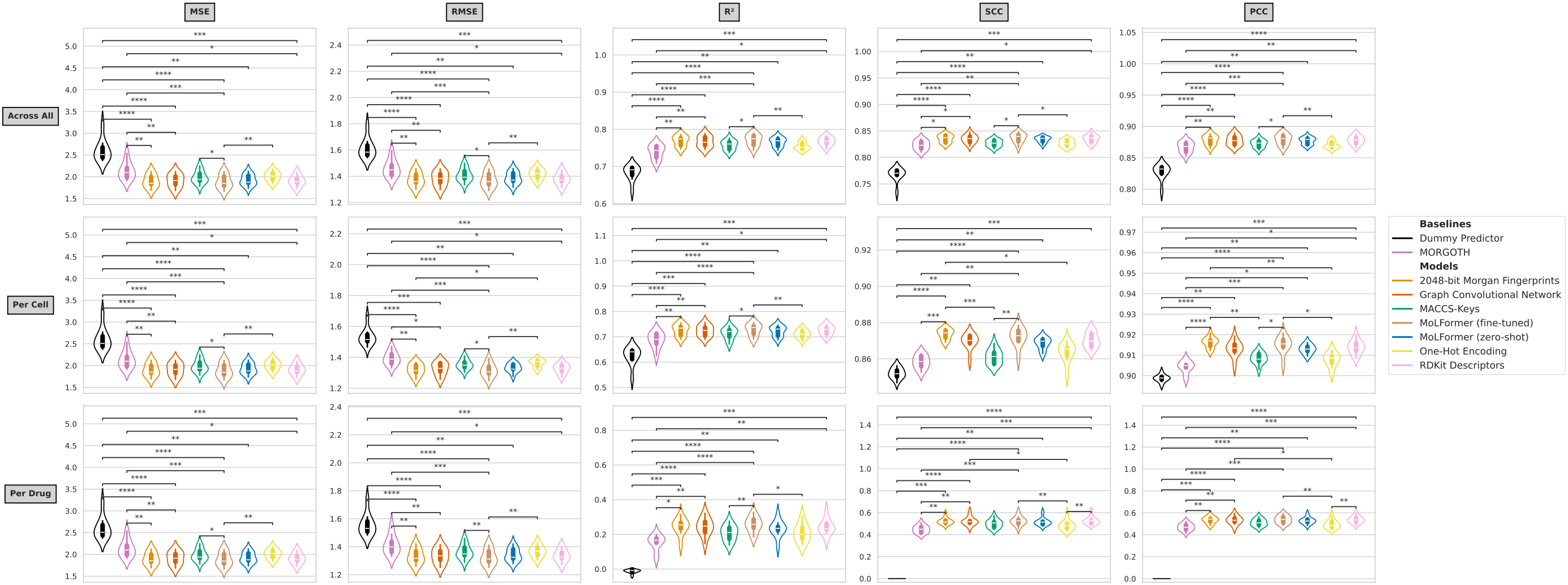
Violin plots of all measured performance metrics of the tested models in the regression cell-blind split of the drug representation analysis. Each violin consists of the performance metric computed on each of the 10 test sets of the 2x5 repeated cross validation, which denotes the “Across All” row. In the “Per Cell” and “Per Drug” rows, the metrics are computed for each cell/drug in a split, which are then averaged over all cells/drugs of a split.

**Fig. S12.**
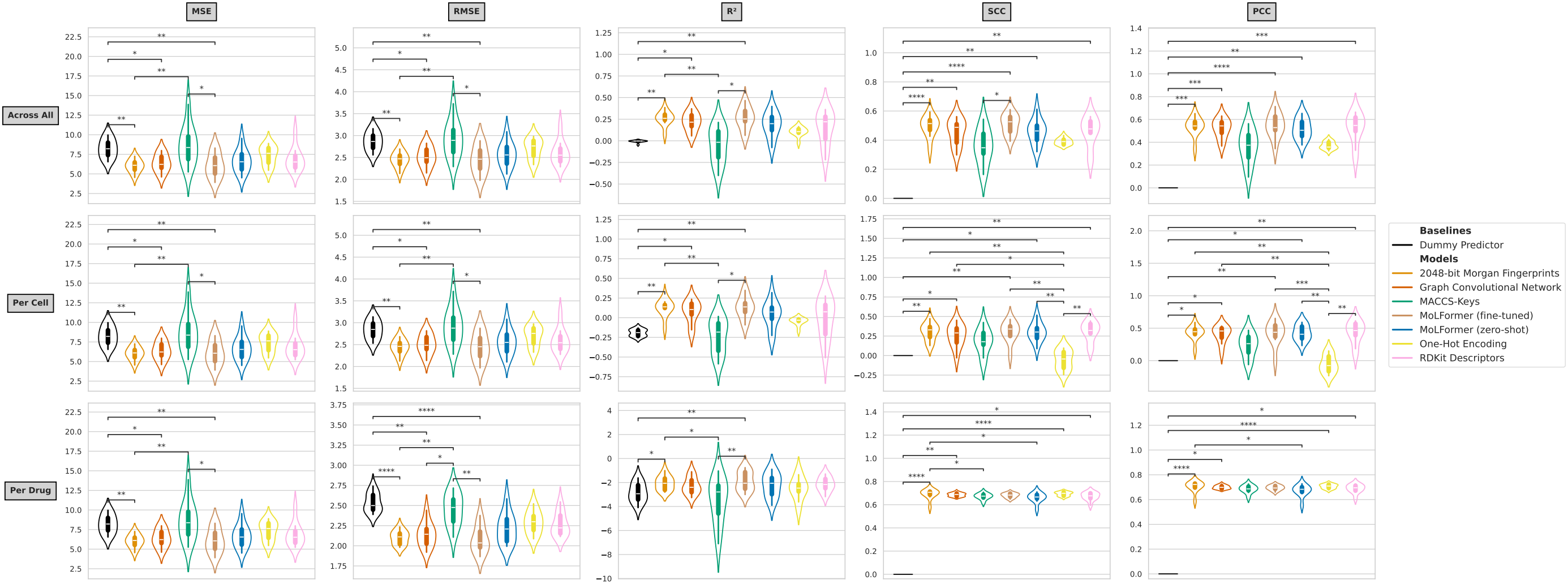
Violin plots of all measured performance metrics of the tested models in the regression drug-blind split of the drug representation analysis. Each violin consists of the performance metric computed on each of the 10 test sets of the 2x5 repeated cross validation, which denotes the “Across All” row. In the “Per Cell” and “Per Drug” rows, the metrics are computed for each cell/drug in a split, which are then averaged over all cells/drugs of a split.

**Fig. S13.**
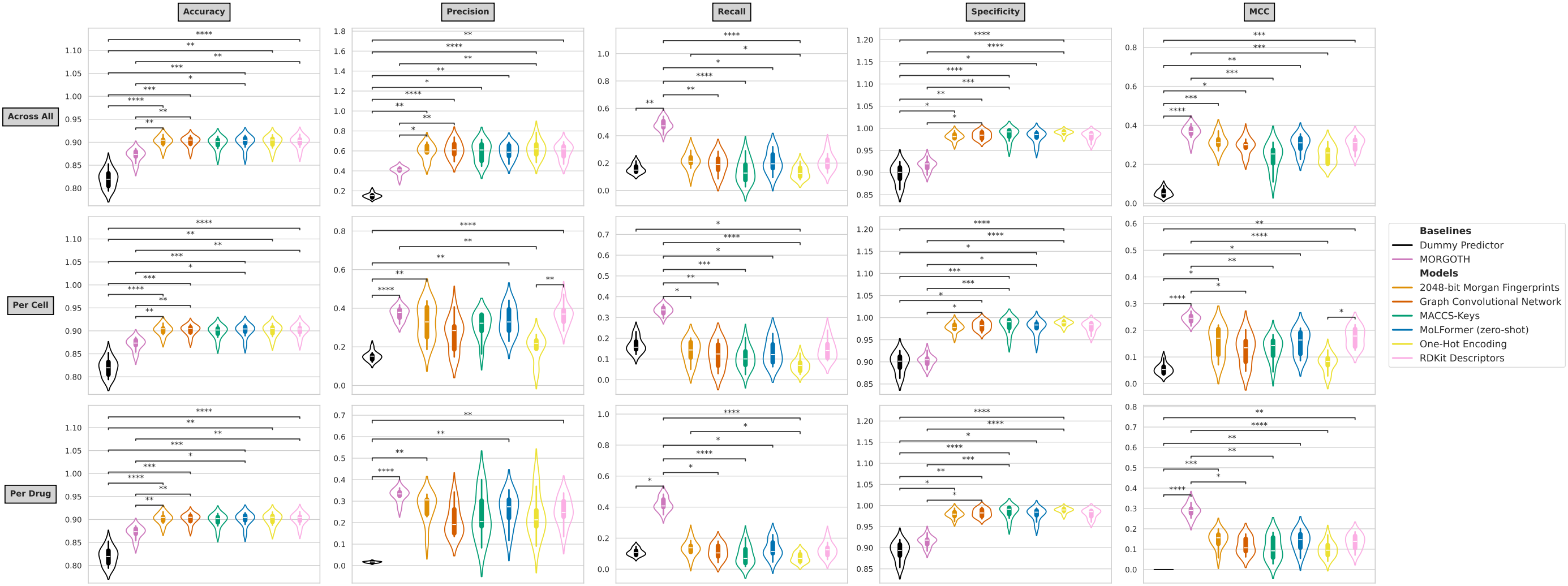
Violin plots of all measured performance metrics of the tested models in the classification cell-blind split of the drug representation analysis. Each violin consists of the performance metric computed on each of the 10 test sets of the 2x5 repeated cross validation, which denotes the “Across All” row. In the “Per Cell” and “Per Drug” rows, the metrics are computed for each cell/drug in a split, which are then averaged over all cells/drugs of a split.

**Fig. S14.**
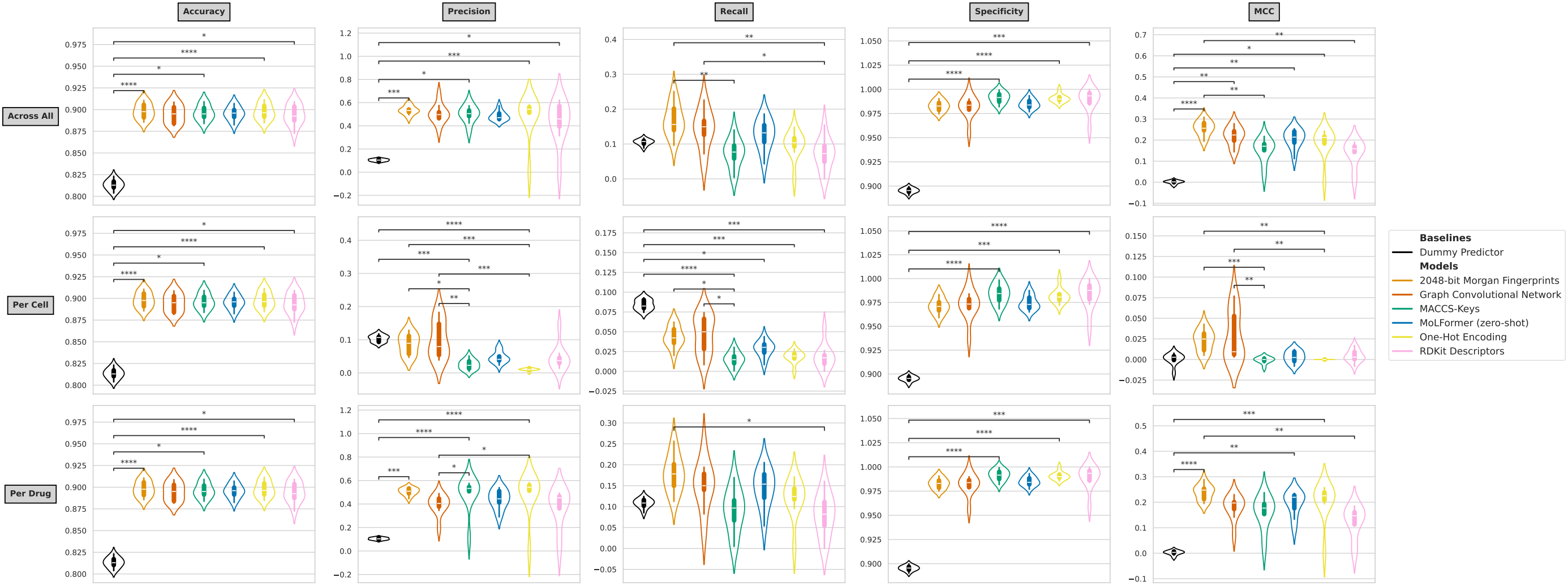
Violin plots of all measured performance metrics of the tested models in the classification drug-blind split of the drug representation analysis. Each violin consists of the performance metric computed on each of the 10 test sets of the 2x5 repeated cross validation, which denotes the “Across All” row. In the “Per Cell” and “Per Drug” rows, the metrics are computed for each cell/drug in a split, which are then averaged over all cells/drugs of a split.

### Interpreting Model Predictions

**Fig. S15.**
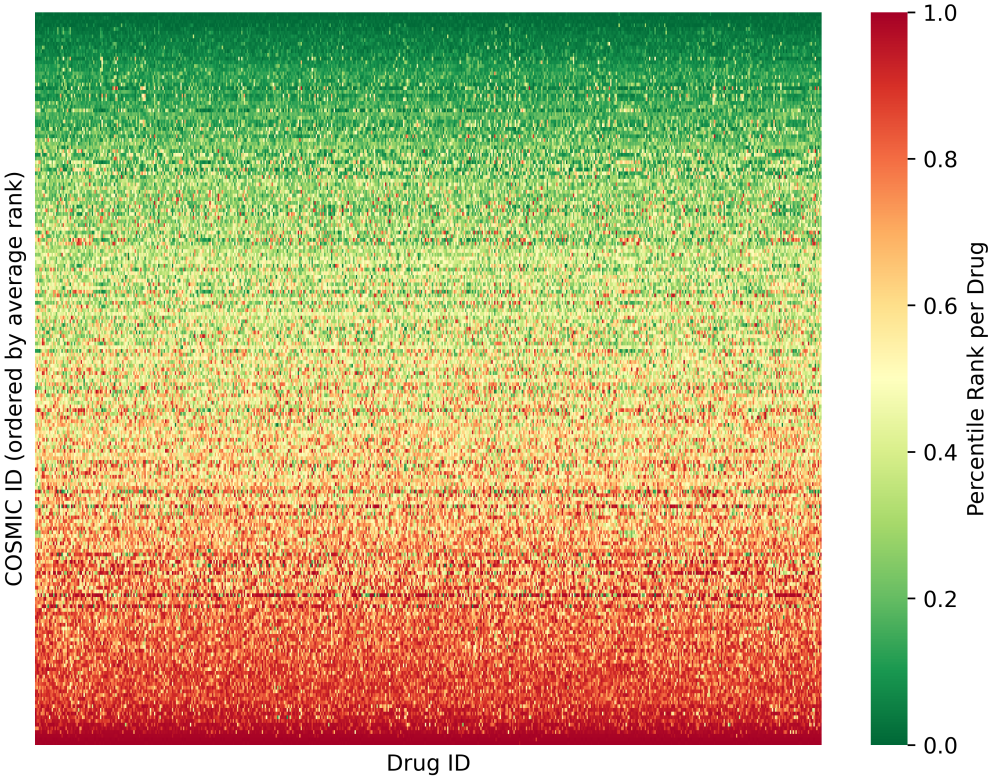
Heatmap of IC_50_ values ranked by drug for all cell lines. For every drug, the percentile ranks of the cell lines by their IC_50_ values were computed. The cell lines (COSMIC ID) are sorted by their rank averaged across all drugs and plotted for all cell lines and drugs. The plot reveals an inherent, drug-independent sensitivity profile across cell lines: Rather than responding selectively to specific compounds, several cell lines consistently rank higher/lower than others across nearly all tested drugs.

**Fig. S16.**
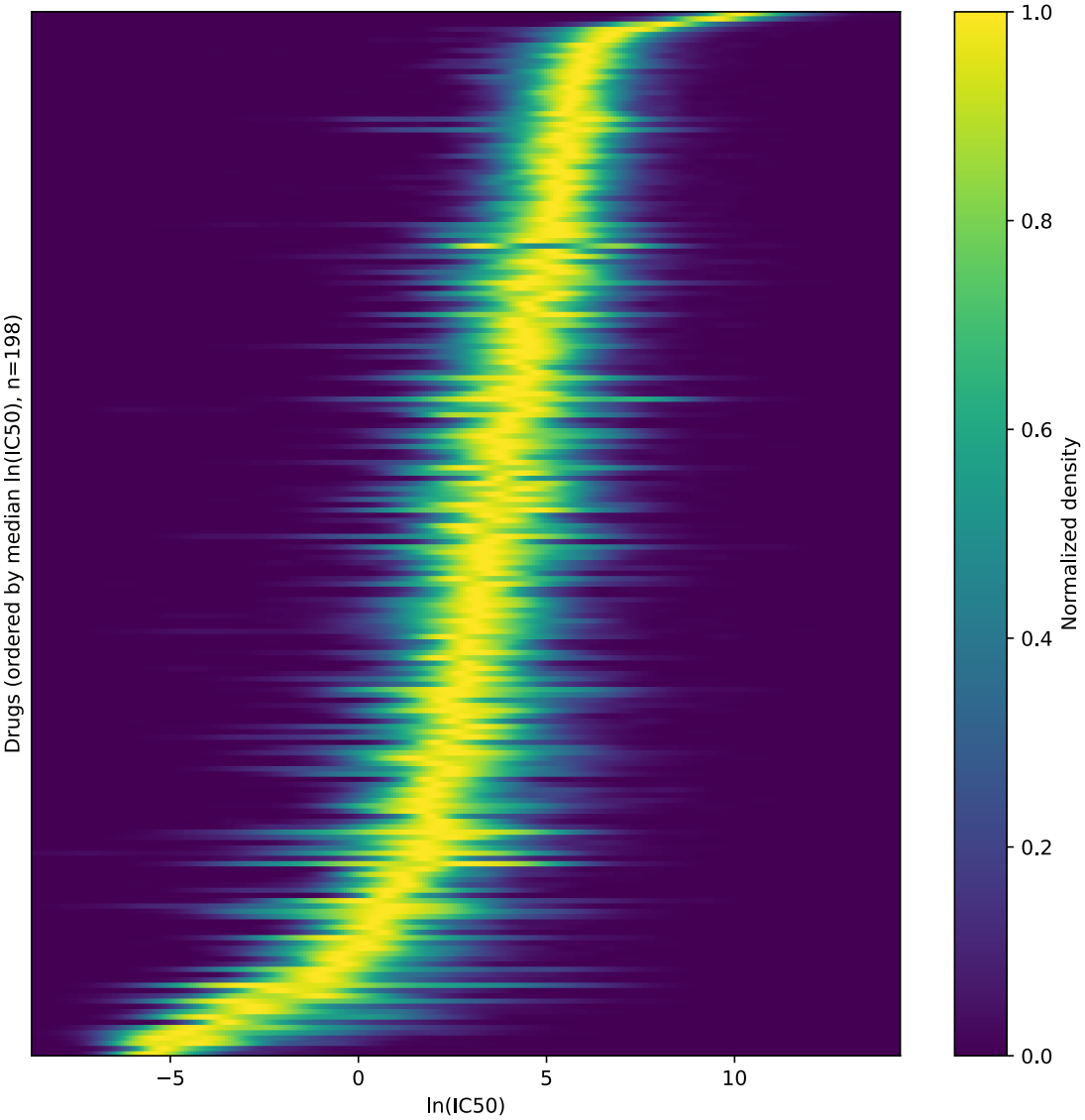
Normalized kernel density of ln(IC_50_) values for every drug in the dataset. The normalized kernel density was computed for the ln(IC_50_) values for each drug. Drugs were then ranked by their median ln(IC_50_) and their normalized density plotted. The plot visualizes the concentration ranges of every drug and the inherent ordering of drugs in the dataset.

**Fig. S17.**
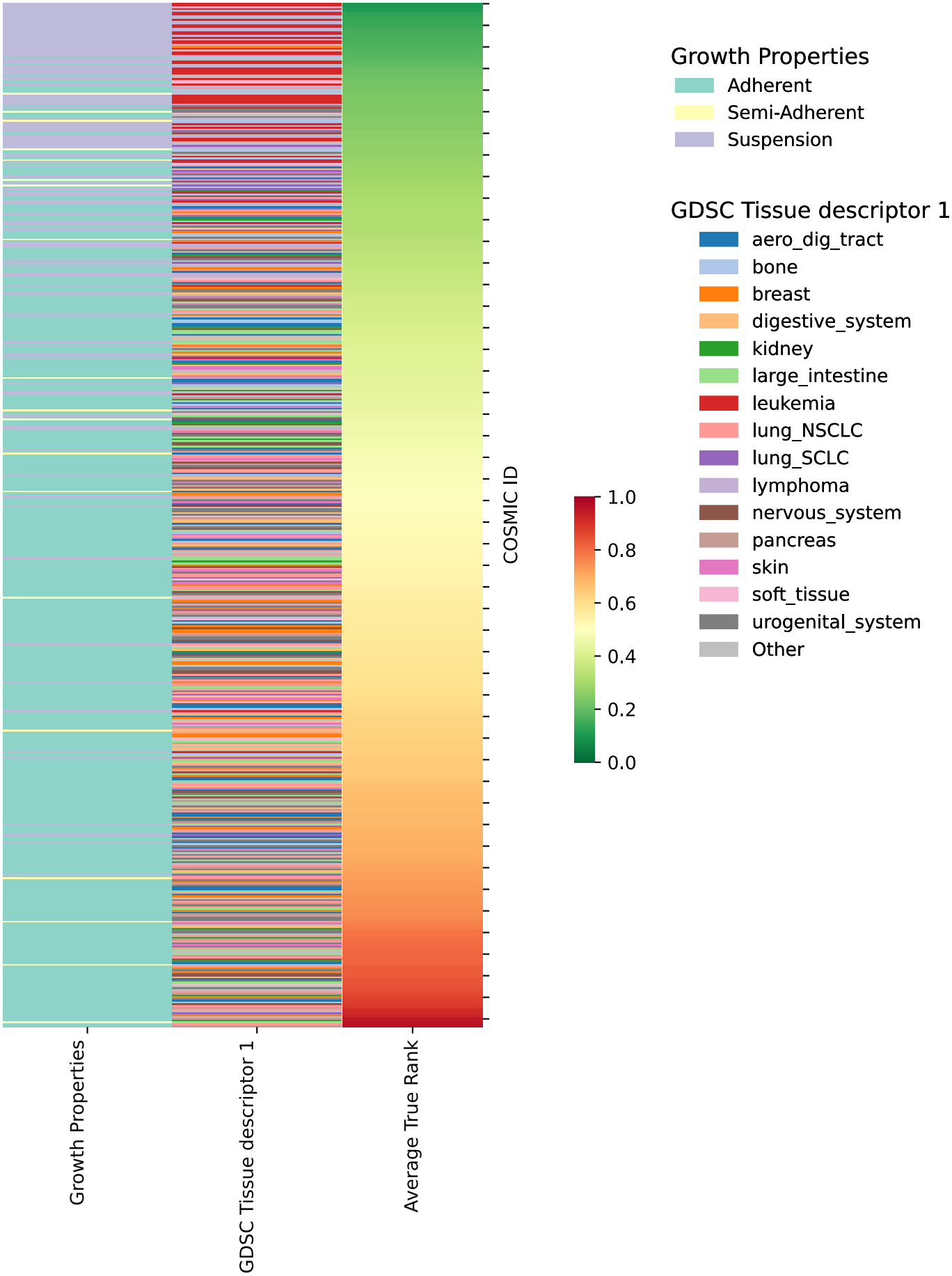
Heatmap of the average percentage rank of the IC_50_ values of a cell line across drugs and the growth properties and GDSC tissue descriptor of the cell line. The average true rank displays the average of each row (cell line) from Figure S15 next to the growth properties and the top 15 GDSC tissue descriptors with most entries. All further tissue descriptors are summarized as ‘Other’.

**Fig. S18.**
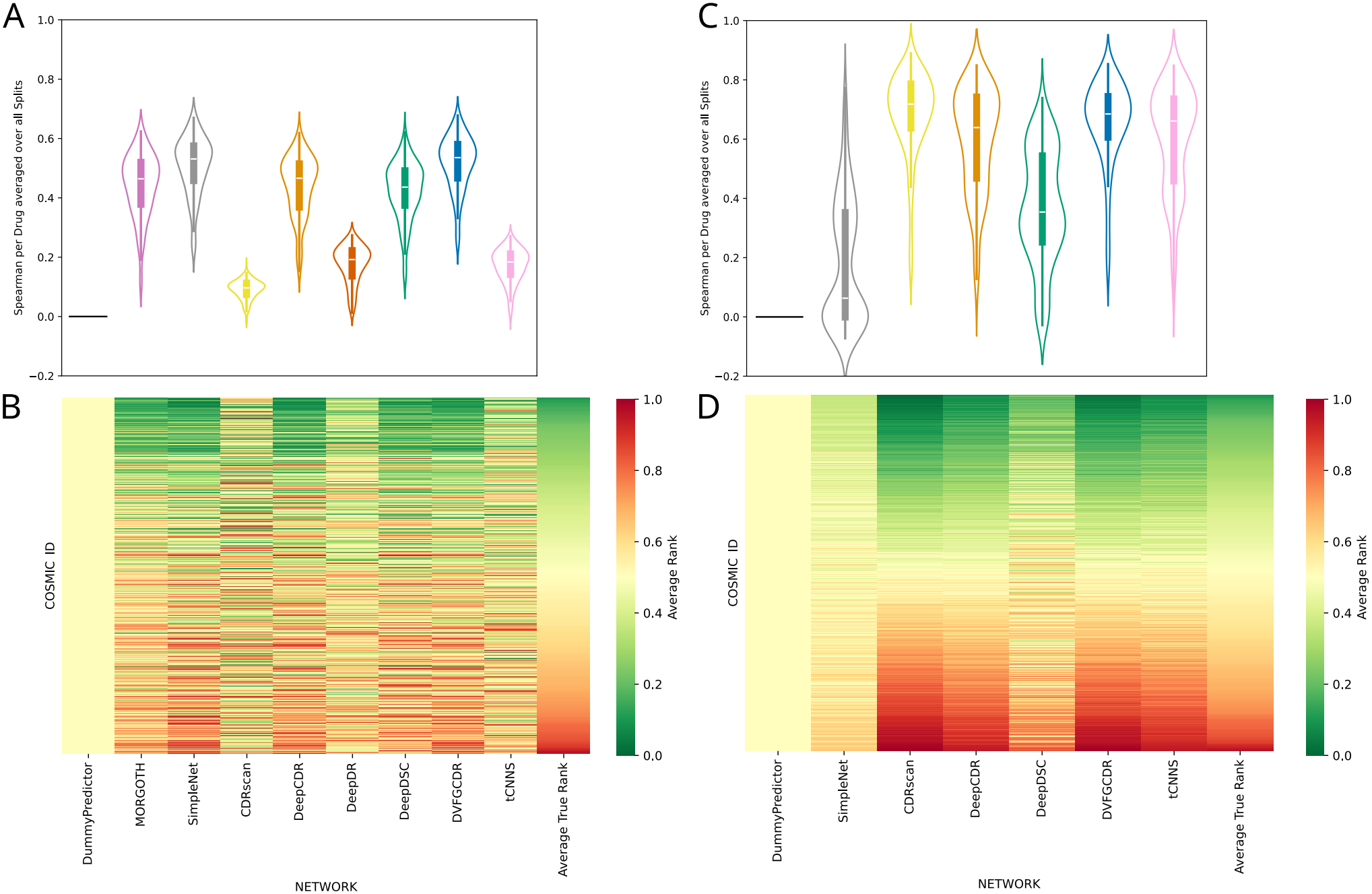
Comparison of SCC per drug and the average rank for each model and cell line between the cell- and drug-blind experiments. **A** Violin plot showing the SCC of true vs. predicted values for every drug averaged across all splits in the repeated CV of the cell-blind experiment. Each violin consists of the R^2^ for each of the 198 drugs. **B** Predicted rank for each cell line and model compared to the true average rank of the cell line in the cell-blind experiment. **C** Violin plot showing the SCC of true vs. predicted values for every drug averaged across all splits in the repeated CV of the drug-blind experiment. Each violin consists of the R^2^ for each of the 198 drugs. **D** Predicted rank for each cell line and model compared to the true average rank of the cell line in the drug-blind experiment. The plots are aligned vertically so that each column on the x-axis in B and D corresponds to one violin in A and C, respectively.

**Fig. S19.**
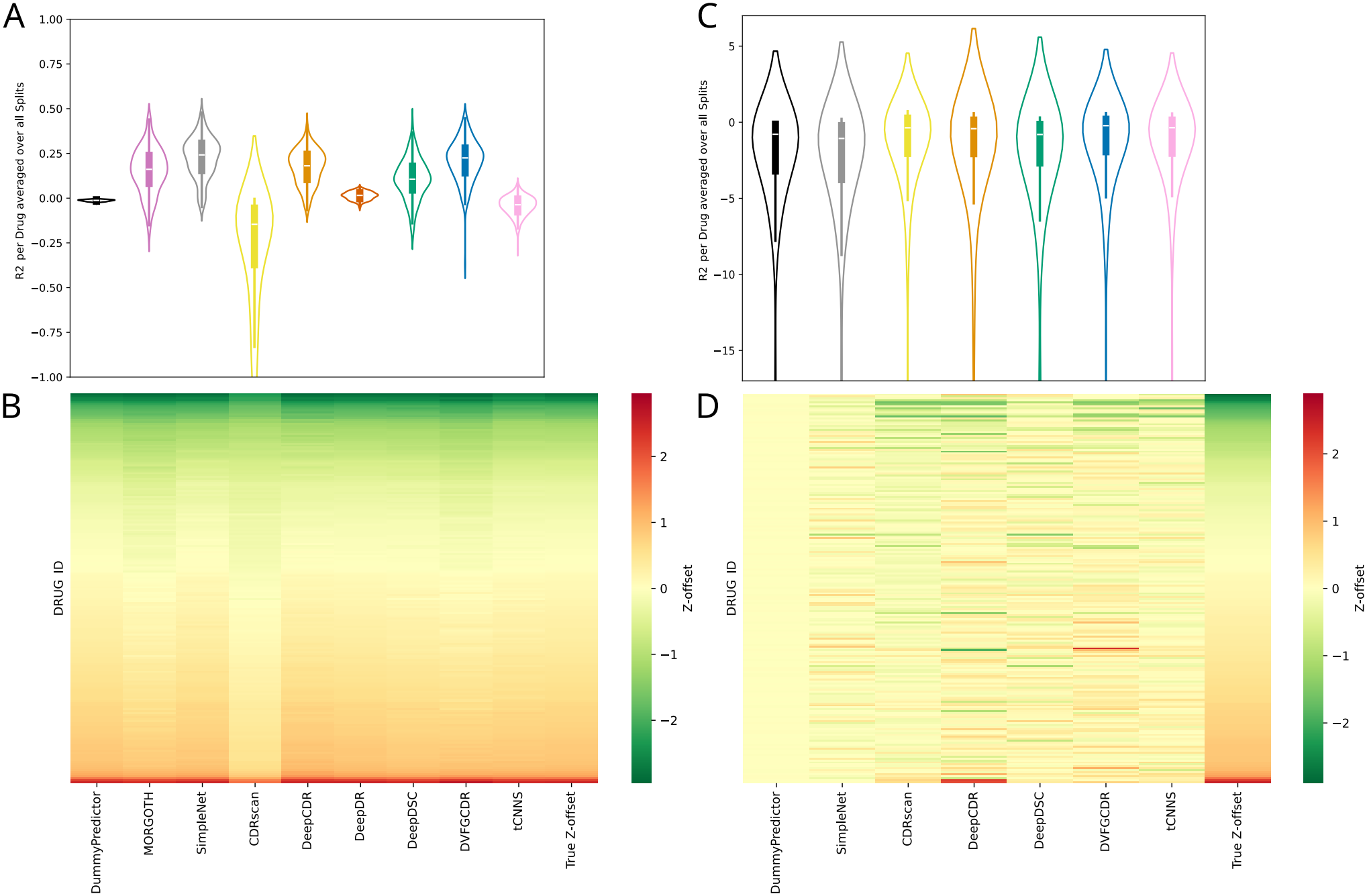
Comparison of R^2^ per drug and the Z-score for each model and drug between the cell- and drug-blind experiments. **A** Violin plot showing the R^2^ of true vs. predicted values for every drug averaged across all splits in the repeated CV of the cell-blind experiment. Each violin consists of the R^2^ for each of the 198 drugs. **B** Predicted Z-score to the mean IC_50_for each drug and model compared to the true Z-score of the drug in the cell-blind experiment. **C** Violin plot showing the R^2^ of true vs. predicted values for every drug averaged across all splits in the repeated CV of the drug-blind experiment. Each violin consists of the R^2^ for each of the 198 drugs. **D** Predicted Z-score to the mean IC_50_for each drug and model compared to the true Z-score of the drug in the drug-blind experiment. The plots are aligned vertically so that each column on the x-axis in B and D corresponds to one violin in A and C, respectively.

## Footnotes

1 https://depmap.org/portal/

2 https://cellmodelpassports.sanger.ac.uk/

3 https://hub.docker.com/r/pytorchlightning/pytorch_lightning

4 https://www.tensorflow.org/versions/r1.15/api_docs/python/tf/contrib/optimizer_v2/AdamOptimizer

